# Pathogenic signal peptide variants in the barrier protein DBD-2 affect apical ECM secretion and are suppressed by altered signal peptidase function

**DOI:** 10.64898/2026.12.17.773415

**Authors:** Murugesan Pooranachithra, Nimit Jain, Katelyn Kang, Jonathan Hodgkin, Andrew Z. Fire, Andrew D. Chisholm

## Abstract

Mutations in signal peptides of secreted proteins often have dominant pathogenic effects that do not result from loss of function of the mutated proteins. We identify the *C. elegans* epidermal morphological mutant *dpy-25(e817)* as a gain of function missense change (P11S) in the signal peptide of the secreted DB domain protein DBD-2. DB domains are related to the Cys-rich repeats of the membrane-anchored glycoprotein RECK. *dbd-2(P11S)* mutants display defective epidermal morphogenesis, aberrantly localized <u>a</u>pical <u>e</u>xtra<u>c</u>ellular <u>m</u>atrix (aECM) components, and late-onset defects in the skin permeability barrier. In contrast, loss of *dbd-2* function strongly impairs permeability barrier function yet has mild effects on aECM organization. DBD-2(P11S) proteins accumulate in the endoplasmic reticulum and trigger stress responses. DBD-2(P11S) phenotypes are suppressed by alteration of nearby signal peptide residues and by missense alterations in the signal peptidase subunit SEC-11. DBD-2(P11S) provides a tractable model for pathogenic effects of signal peptide variants.

## Introduction

Secreted proteins comprise 20-30% of the human proteome (Uhlen et al., 2019) and play myriad roles in signaling, cellular interactions, and the extracellular matrix. Proteins are primarily targeted to the conventional secretory pathway via their N-terminal signal peptides (SP) (Blobel and Dobberstein, 1975a, b). Extensive analysis in prokaryotes and eukaryotes has led to a detailed mechanistic understanding of how the SP is recognized by the signal recognition particle (SRP) (Akopian et al., 2013), the Sec61 protein-conducting channel and the signal peptidase complex (SPC), together resulting in translocation of the nascent chain into the ER and correct cleavage of the SP (Liaci and Forster, 2021). SPs themselves contain complex determinants of protein targeting and translocation efficiency (Hegde and Bernstein, 2006), and studies of the effects of mutations within the SP have elucidated the cellular consequences of defects in SP recognition and/or aberrant transit through the secretory pathway.

The effects of SP mutations varies with their position within the SP (Gutierrez Guarnizo et al., 2023). SPs contain 3 regions (von Heijne, 1985): a positively charged N-terminus (the n-region), a central hydrophobic helical core (h-region) and a C-terminal region recognized by signal peptidases (c-region). The h-region is directly involved in binding to SRP, and mutations affecting the h-region lead to protein secretion defects and consequent protein mislocalization to the ER or to the cytoplasm. Mislocalized proteins are recognized and removed by a variety of quality control systems (Juszkiewicz and Hegde, 2018). Mistargeting of secreted proteins can also lead to degradation of the cognate mRNA (Karamyshev et al., 2014). However, the capacity for cellular quality control can get overwhelmed, especially when a highly abundant protein in the cell bears a SP mutation. Several human genetic diseases are noteworthy in this regard, wherein SP mutations cause gain-of-function dominant phenotypes distinct from the loss-of-function phenotypes of the SP-containing proteins. For example, an autosomal dominant form of parathyroidism results from a C18R change in the h-region of parathyroid hormone SP (Karaplis et al., 1995). Mutation of the preproinsulin SP results in autosomal dominant neonatal diabetes due to proteotoxicity via a variety of mechanisms (Guo et al., 2014). Likewise, mutation of the amelogenin SP causes a form of amelogenesis imperfecta (Wang et al., 2024). In these cases, the pathogenic mechanism appears to involve aberrant gain of function whereby the mistargeted protein has toxic effects leading to cell dysfunction or cell death. Such cases typically involve proteins that are abundantly expressed in specific cell types, suggesting mistargeting of highly expressed secreted proteins can overwhelm cellular homeostatic mechanisms (Hegde and Zavodszky, 2019). However, the mechanisms by which such mistargeted proteins cause cell dysfunction, and whether effects of mistargeting can be reversed, remain unclear.

Here we show that the *C. elegans* morphological mutant *dpy-25(e817)* results from a gain of function missense alteration P11S in the signal peptide of DBD-2, a member of the enigmatic DB domain protein family. DBD-2 is secreted by the epidermis and is required for skin integrity and permeability barrier function. The DBD-2(P11S) mutant protein is aberrantly trafficked in the secretory pathway and leads to mislocalization of several extracellular matrix proteins. Using forward genetic screening we find that secretion and developmental defects of DBD-2(P11S) mutants can be suppressed by altered function mutations in the signal peptidase catalytic subunit SEC-11. Our work reveals the *in vivo* function of a DB domain protein and provides a new model for the pathogenic effects of signal peptide mutations.

## Results

### *dpy-25(e817)* is a missense mutation in the signal peptide of DBD-2 with dominant gain-of-function effects on body morphology

The body morphology gene *dpy-25* was defined by a single semidominant mutant allele, *e817* (Hodgkin, 1983). *e817* homozygotes display severe body morphology defects (Dumpy, Dpy, body length ∼40% of wild type) (**Fig 1A,B**). The semidominant nature of *e817* allowed isolation of chromosomal deficiencies (Df) spanning *dpy-25* (Chen et al., 1992); moreover, as *e817/Df* animals had semi-Dpy phenotypes similar to *e817/+* heterozygotes (Chen et al., 1992), *e817* is a gain of function mutation. *dpy-25(e817)* was mapped between *hlh-1* and *vab-1* on chromosome II, a ∼50 kb region containing 10 protein coding genes (**Fig S1A**). We performed whole genome sequence analysis of *dpy-25(e817)* animals and identified a SNP causing a missense alteration P11S in the predicted signal peptide (SP) of DBD-2 (<u>DB D</u>omain containing protein; **Fig 1C**).

**Figure 1.**
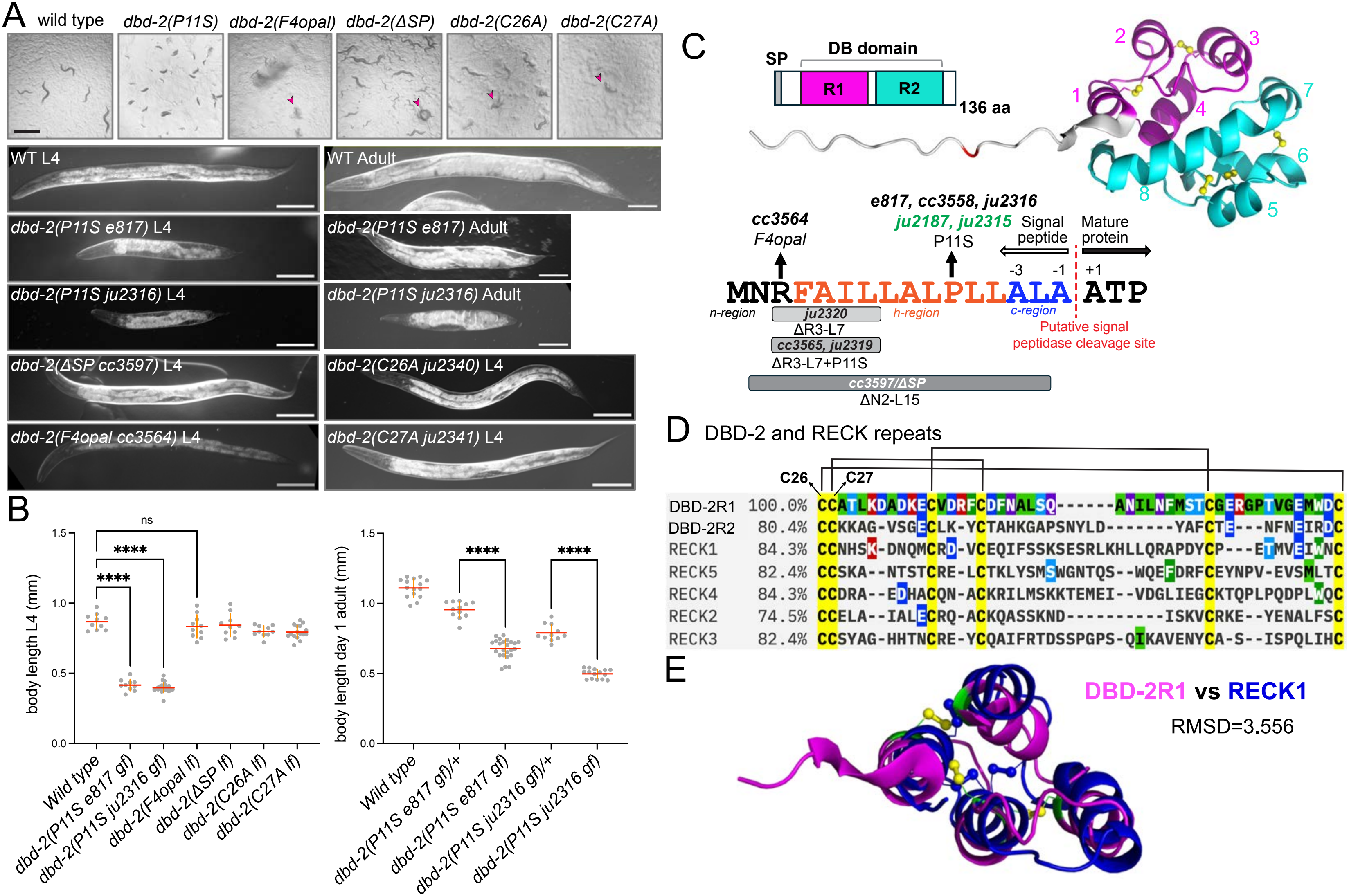
DBD-2(P11S) is the causative mutation for the classical *dpy-25(e817)* allele. A. Dissection microscope images (scale, 1 mm) and representative brightfield images (scale, 100 μm) of wild type, *dbd-2(e817[P11S])*, *dbd-2(cc3564[F4opal]), dbd-2(cc3597lf[ΔN2-L15,ΔSP])*, *dbd-2(ju2340[C26A])*, and *dbd-2(ju2341[C27A])*. Dissection microscope images are mixed populations, brightfield images are L4 or adult stage, 10x magnification. B. Quantitation of body length in L4 and day 1 adult wild type and *dbd-2* mutants. Left panel, *dbd-2(P11S)* mutants display severely reduced body length at L4 stage; *dbd-2(lf)* mutants have normal body length, Right panel, *dbd-2(P11S)* mutations have semidominant effects on body length, adult stage. Statistics, one-way ANOVA and Šidák’s post test; ns, not significant; ****, P < 0.001. C. DBD-2 domain structure and Alphafold predicted protein structure. Secretion signal peptide as predicted by SignalP 6.0. Red residues F4-L13 form the hydrophobic core (h-region). The SP is predicted to be cleaved after A16, yielding a mature protein of 120 aa. Amino acid changes corresponding to mutations described in the text are indicated. P11 is indicated in red; repeat 1 (R1) of the DB domain is magenta and repeat 2 is light blue; helices 1-8 are numbered. Among DB domains, the second repeat is less conserved (Pei et al., 2024). Cysteine side chains are in yellow. Below, sequence of the DBD-2 signal peptide (SP), showing the n-, h-, and c-regions in black, red, and blue, respectively. A14 and A16 occupy the −3 and −1 positions relative to the predicted cleavage site. Positions of Pro11 and mutations described in the text are shown. Alleles labeled in green were induced in the DBD-2::mNG(*syb9531*) background. Editing *e817* also yielded a shorter in-frame deletion (*cc3565*, ΔR3-L7) that reverted *e817* Dpy phenotypes to wild-type. D. Alignment of the two DBD-2 DB domain repeats (R1 and R2) with human RECK cysteine -rich repeats 1-5. The 6 Cys residues are fully conserved, whereas other residues are highly variable. Predicted disulfide bridges are indicated based on the crystal structure of RECK Cys knot 4 (Chang et al., 2020), and AlphaFold. The DBD-2 repeats have consensus CC-X_8-9_-C-X_3-4_-C-X_15-16_-C-X_9-12_-C, the RECK CC repeats have consensus CC-X_7–8_-C-X_3_-C-X_12–22_-C-X_9–12_-C. E. Superposition of DBD-2 repeat 1 (purple) and RECK CC repeat 1 (dark blue) structures created in PyMOL; disulfide bonds are shown as ball-and-stick representations, highlighted in yellow for DBD-2 and dark blue for RECK.

Genome editing of the equivalent mutation in two reference backgrounds (*cc3558* in CGC1 and *ju2316* in N2) resulted in similar Dpy phenotypes at the L4 stage. However, *ju2316* mutants had slightly shorter body length than *e817* as day 1 adults, both as heterozygotes and homozygotes (**Fig 1B**), possibly reflecting differences in background between the original *e817* strain and the CGC1 and N2 strains. Below, we refer to gain of function alleles *e817*, *cc3558*, and *ju2316* collectively as *dbd-2(P11S)*.

The DB domain (InterPro IPR002602; DB is an arbitrary code) contains two repeats (here named R1 and R2) each predicted to form 4 α helices connected by disulfide bonds between 6 conserved Cys residues per repeat (**Fig 1C,D**). While the function of the DB domain has not yet been defined, DBD-2 is highly conserved within nematodes (**Fig S1B,C**). DBD-2 was previously named DAO-2 (<u>da</u>f-2 pathway <u>o</u>ver and underexpressed) based on its expression profile (Yu and Larsen, 2001) and is here renamed DBD-2 to reflect its structure. The *C. elegans* genome contains 20 *dbd* genes (**Fig S2A**), of which DBD-2 is the smallest, predicted to contain 120 aa residues after cleavage of its 16 aa predicted SP. The *C. elegans* sex determination protein HER-1 is distantly related to DB domain proteins (see Discussion). DB domains are also found in three *C. elegans* Immunoglobulin domain and DB domain (IGDB) proteins (Wang et al., 2017) and the Drosophila protein CG17839 (Li et al., 2020). The 6-Cys repeats found in DB domains are related to the 6-Cys repeats of vertebrate RECK (Pei et al., 2024), a cell surface glycoprotein implicated in MMP inhibition (Oh et al., 2001) and regulation of Wnt signaling (Vallon et al., 2018). RECK contains 5 tandem 6-Cys repeats, also named CC domains (Chang et al., 2020). Although reminiscent of cystine knots, the DB/RECK 6-Cys repeats have a different pattern of disulfide bonds and therefore represent a distinct domain family. The six conserved Cys residues in RECK CC domains contribute to the formation and stabilization of a four-helix bundle (Chang et al., 2020). Similarly, DBD-2R1 and DBD-2R2 are each predicted to adopt a four-helix bundle stabilized by 3 pairs of disulfide bonds. Structural alignment of DBD-2R1 with the RECK CC1 domain revealed a similar overall architecture (**Fig 1E**). Single-cell transcriptomics of *C. elegans* (Taylor et al., 2021) indicates that *dbd* genes are highly expressed in epidermal or glial cells (**Fig S2B**) suggesting they may play related roles in barrier epithelia.

### DBD-2 functions in the skin permeability barrier

We next sought to generate *dbd-2* loss of function (lf) mutations by CRISPR editing in the *dbd-2(e817[P11S])* background and visual screening for restoration of normal body length (**Fig 1A,C**: see Methods). We identified *cc3564*, causing a premature stop codon (Phe4opal), and in-frame deletion within the SP (*cc3597,* ΔN2-L15, designated “ΔSP”). The two strong *dbd-2(lf)* alleles *cc3564[F4opal]* and *cc3597[ΔSP]* resulted in similar recessive phenotypes of slow larval growth and pale intestines but had normal body length as L4s, and are both referred to as *dbd-2(lf)* (**Fig 1A,B**). *dbd-2(lf)* mutants could be propagated as homozygous strains, however 90% of *dbd-2(lf)* adults died at onset of egg laying due to rupture at the vulva, resulting in small brood sizes from 9-20. The highly penetrant vulval rupture precluded quantitation of *dbd-2(lf)* body length at adult stages. At 15°C *dbd-2(lf)* animals had slightly higher brood sizes (e.g., ∼29 for *dbd-2(F4opal)*) but were very slow growing. Vulval cuticle morphology appeared normal in early to mid L4 stage in *dbd-2(lf)* animals but became distorted by late L4 and herniated in young adults (**Fig 2A**). Mutation of conserved Cysteine residues in the DB repeats such as C26A or C27A resulted in strong loss of function phenotypes (**Fig 1A**).

**Figure 2.**
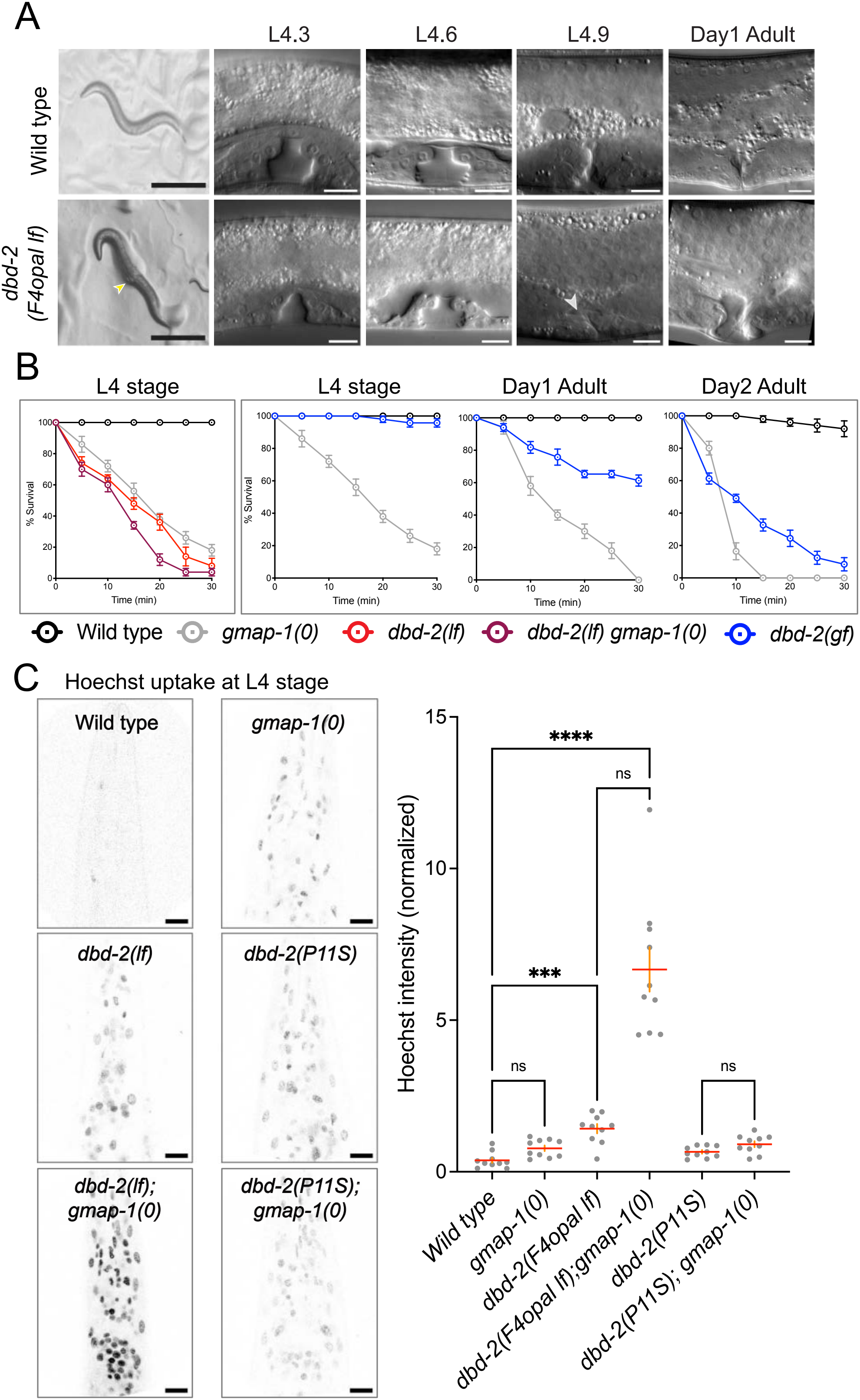
DBD-2 functions in the skin permeability barrier. A. *dbd-2(lf)* mutants display defects in vulval integrity. Left panel, dissection microscope images showing vulval protrusion (arrowhead) in *dbd-2(lf)* young adult. Scale, 500 μm. Right, DIC images showing vulval morphology in wild type and *dbd-2*(*cc3564[F4opal]*) animals at L4.3, L4.6, L4.9, and day 1 adult stages (Mok et al., 2015). Vulval morphology appeared largely normal at mid L4, then became asymmetrical (arrowhead, L4.9), and herniated by the first day of adulthood. Scale, 10 μm. B. Permeability barrier function assayed by survival in hypotonic solution. *dbd-2(cc3597lf[ΔN2-L15])* L4 animals displayed severe barrier defects, with 20% survival in dH_2_O at 30 min compared to 100% for wild type and <20% for *gmap-1(ulb13)*. Survival of adult *dbd-2(lf)* animals was not assayed as most died due to vulval rupture prior to incubation in hypotonic solution. *dbd-2(P11S)* animals (blue) displayed normal barrier function at L4 stage, then became progressively more defective at day 1 and day 2 adult stage. Fraction survival plotted versus time in min; each data point represents the mean survival of 3 sets of 10 animals each. C. Permeability barrier assayed by Hoechst 33342 dye uptake. Left panel, confocal images of Hoechst staining in the head region; scale, 10 μm. Right graph shows quantitation of Hoechst intensity in head region; *dbd-2(cc3564lf[F4opal])* and *dbd-2(lf) gmap-1(0)* mutants displayed significantly elevated Hoechst uptake compared to wild type at L4 stage. *dbd-2(P11S)* mutants displayed mildly elevated Hoechst dye uptake that awas not significantly enhanced by *gmap-1(0)*. Statistics, ANOVA and Šidák’s post test; ****, P < 0.0001.

As vulval rupture was suggestive of cuticle integrity defects, we tested epidermal permeability barrier function. *dbd-2(lf)* animals displayed significantly reduced survival under hypotonic stress in L4 and adult stages, with 80-90% inviable after 30 min incubation in distilled water (**Fig 2B**). In contrast, *dbd-2(P11S)* mutants had normal barrier function at L4 stage but displayed progressively more severe barrier defects in adulthood (**Fig 2B**). *dbd-2(lf)* animals displayed significantly increased uptake of Hoechst dye by L4 stage (**Fig 2C**), whereas *dbd-2(P11S)* mutants showed increased uptake beginning in day 1 adult. Epidermal permeability barrier function allows dauer larvae to resist treatment with 1% SDS (Nika et al., 2016). *dbd-2(lf)* dauer larvae appeared morphologically normal but were extremely sensitive to SDS, in that 0% *dbd-2(lf)* dauers survived 10 min in 1% SDS, compared to 100% of wild type and 15% of *gmap-1(ulb13)* null (0) mutants. Animals with dauer-like morphology were less readily observed in *dbd-2(P11S)* strains, likely due to their extreme Dpy phenotype; however, at a population level some *dbd-2(P11S)* animals survived 30 min SDS treatment, consistent with mild defects in barrier function. These observations suggest DBD-2 functions in the permeability barrier at multiple stages.

We assessed whether *dbd-2* mutants interacted with other permeability barrier defective mutants such as the lipid transfer protein *gmap-1* (Njume et al., 2022). Notably, double mutants of *dbd-2(lf)* and *gmap-1(0)* mutant animals displayed strongly synergistic defects in permeability barrier function as assessed by Hoechst dye uptake (**Fig 2C**) and mild enhancement of body length defects (**Fig S3A**). Expression of a GMAP-1::mNG (mNeonGreen) fusion protein was slightly reduced in *dbd-2(lf)* and *dbd-2(P11S)* mutants (**Fig S3C**). These observations suggest that DBD-2 acts largely in parallel with the GMAP-1 lipid transfer pathway in barrier function and skin morphogenesis.

#### The epidermal aECM is disrupted in *dbd-2(P11S)* but not in *dbd-2(lf)* animals

Defects in the epidermal <u>a</u>pical <u>e</u>xtra<u>c</u>ellular <u>m</u>atrix (aECM) or cuticle are a common cause of body morphology or permeability barrier defects (Sandhu et al., 2021). We found that *dbd-2(P11S)* animals displayed numerous defects in cuticle structure (**Fig 3A**). Adult lateral alae were frequently misshapen and formed branches or loops. Most *dbd-2(P11S)* adults also displayed refractile autofluorescent disk-shaped structures up to 10 μm in diameter, scattered over the body and visible in shed cuticles (**Fig 3A, Fig S3B**). Similar autofluorescent structures have been observed in other cuticle mutants (Tong et al., 2009) and resemble scars induced by skin wounding (Pujol et al., 2008). *dbd-2(P11S)* and *dbd-2(lf)* animals also displayed low-penetrance defects in molting (**Fig S3B**).

**Figure 3.**
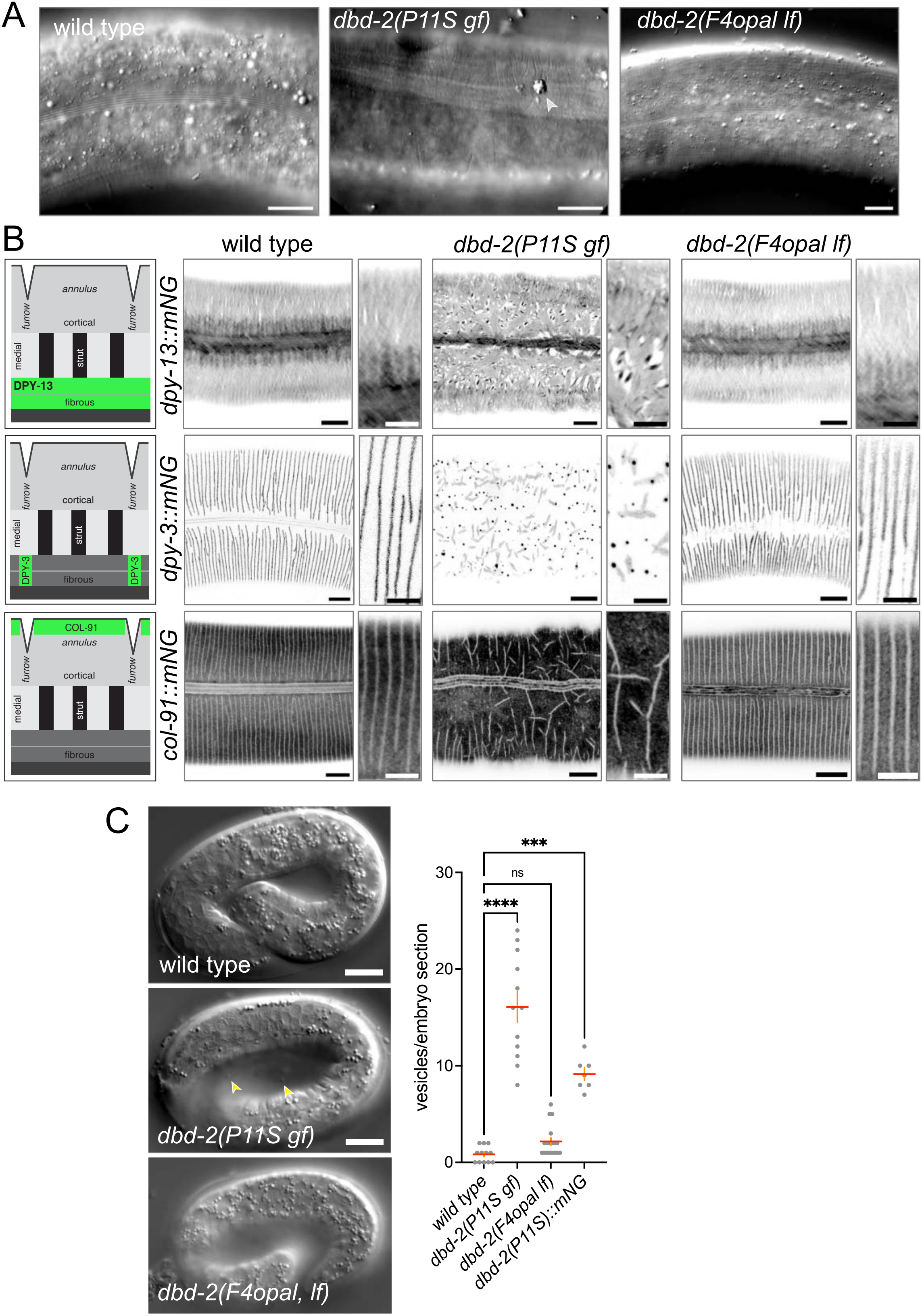
DBD-2(P11S) affects localization of apical extracellular matrix proteins. A. Adult cuticle visualized in DIC of adult head region. Cuticular annuli and furrows were present in *dbd-2(e817gf[P11S]* and *dbd-2(cc3597lf[ΔN2-L15])* animals. *dbd-2(e817gf[P11S])* animals displayed frequent scar-like structures (arrowhead); these were rarely observed in *dbd-2(lf)* animals. Scale, 10 μm. B. Localization of apical ECM markers DPY-13::mNG, DPY-3::mNG, and COL-91::mNG in wild type, *dbd-2(e817gf[P11S])* and *dbd-2(cc3564lf[F4opal])*. Inverted grayscale. Single confocal slices from day 1 adults, lateral views of mid body. Main panels are ∼50-60 μm squares; magnified insets are 10 μm wide. Scales, 10 μm (main panel) and 5 μm (insets). Cartoons on the left depict localization to cuticle substructures (Ragle et al., 2026). C. DIC images and quantitation of extraembryonic vesicle-like particles in *dbd-2(e817gf[P11S])* but not in *dbd-2(cc3564lf)* late-stage embryos. Scale, 10 μm. Statistics, Kruskal-Wallis test; ns, not significant; ***, P < 0.001; ****, P < 0.0001.

We next examined specific aECM components using a panel of mNG-tagged knock-in markers (Ragle et al., 2026). The epidermal aECM or cuticle forms 1-2 μm wide circumferential ridges or annuli, marked by collagens such as DPY-13. In *dbd-2(P11S)* mutants, DPY-13::mNG localized to short thick bands resembling the ‘amorphous annuli’ observed in *dpy-7* mutants (Thein et al., 2003) (**Fig 3B**). Annuli are separated by circumferential furrows, marked by collagens such as DPY-3 (**Fig 3B**). In *dbd-2(P11S)* mutants, DPY-3::mNG formed shorter, thicker and disorganized lines as well as brighter puncta at the end of lines (**Fig 3B**), reminiscent of DPY-7 mislocalization in furrow collagen mutants such as *dpy-3* (McMahon et al., 2003). We further examined COL-91::mNG, which localizes to the cortical layer (Ragle et al., 2026). In *dbd-2(P11S)* mutants, COL-91::mNG retained localization to the annular cortex; furrowed regions lacking COL-91::mNG were short and branched, also reminiscent of furrow collagen mutants. In contrast, *dbd-2(lf)* mutants displayed grossly normal aECM marker localization, although fluorescence levels were slightly lower and the cuticle surface was uneven compared to the wild type (**Fig 3B**). As the pattern of aECM disruption in *dbd-2(P11S)* mutants resembled patterns seen in furrow collagen mutants, DBD-2(P11S) may preferentially disrupt this compartment. In contrast, the basement membrane marker NID-1::mNG (Keeley et al., 2020) localized normally in *dbd-2(P11S)* mutants (**Fig S3C**), suggesting DBD-2(P11S) specifically affects apical ECM.

As *dbd-2* transcripts were highly expressed in embryos (WormBase), we examined embryo morphology in *dbd-2* mutants. Most *dbd-2(P11S)* embryos underwent normal epidermal morphogenesis. Secretion of certain collagens such as DPY-14 (Ragle et al., 2026) were reduced in *dbd-2(P11S)* embryos (**Fig S3D**); colocalization of DPY-14::mNG with an mScarlet (mSc) tagged Golgi protein GOLG-4 (GOLG-4::mSc) was reduced in *dbd-2(P11S)* embryos, consistent with retention earlier in the secretory pathway (**Fig S3D**). We noted that late-stage *dbd-2(P11S)* embryos displayed numerous small vesicles visualized by DIC (0.3-1 μm diameter) in the extraembryonic space (**Fig 3C**) reminiscent of particles seen in *bli-4* subtilisin mutant embryos (Birnbaum et al., 2023). Such vesicles were seen in all *dbd-2(P11S)* embryos by late embryogenesis, but rarely in wild type or in *dbd-2(lf)* embryos. In some *dbd-2(P11S)* embryos the particles appeared to bleb from the epidermal surface, suggesting that extraembryonic vesicles may reflect defects in embryonic epidermis or apical ECM.

### DBD-2(P11S) impairs secretion into extracellular matrix and lumenal spaces

To understand how DBD-2 contributes to epidermal barrier function and morphology, we examined a DBD-2::mNG knock-in *dbd-2(syb9531)* (**Fig 4A, S4; Supplementary Videos 1,2**). In embryos, DBD-2::mNG was first visible as puncta in dorsal epidermal cells soon after their differentiation (∼300 min post fertilization) and subsequently accumulated in the perivitelline space between the embryonic cells and the eggshell, prior to epidermal enclosure (350-390 min) and several hours before secretion of cuticle (∼600 min). In late-stage embryos DBD-2::mNG was visible in the extraembryonic space and accumulated within phagocytic cells (coelomocytes), indicative of secretion into the body cavity (Fares and Greenwald, 2001). In embryonic and larval stages, DBD-2::mNG localized to vesicles within the epidermis and was faintly detectable in the cuticle (**Fig S4A**). DBD-2::mNG was visible in the vulval lumen in the L4 stage (**Fig 4A**) and remained intense in the vulval cuticle of adults. DBD-2::mNG was also detected in cuticles shed after molting (**Fig S4B**). Thus, DBD-2 may be secreted into the external environment as well as localizing to aECM. We did not observe DBD-2::mNG expression in non-epidermal cell types; however, fluorescence was occasionally visible in the posterior pharynx and intestinal lumen of L1 larvae (**Fig S4B**), possibly due to ingestion of DBD-2:mNG from the extraembryonic fluid, where it was most highly detected in late embryos (**Fig 4A, S4C**).

**Figure 4.**
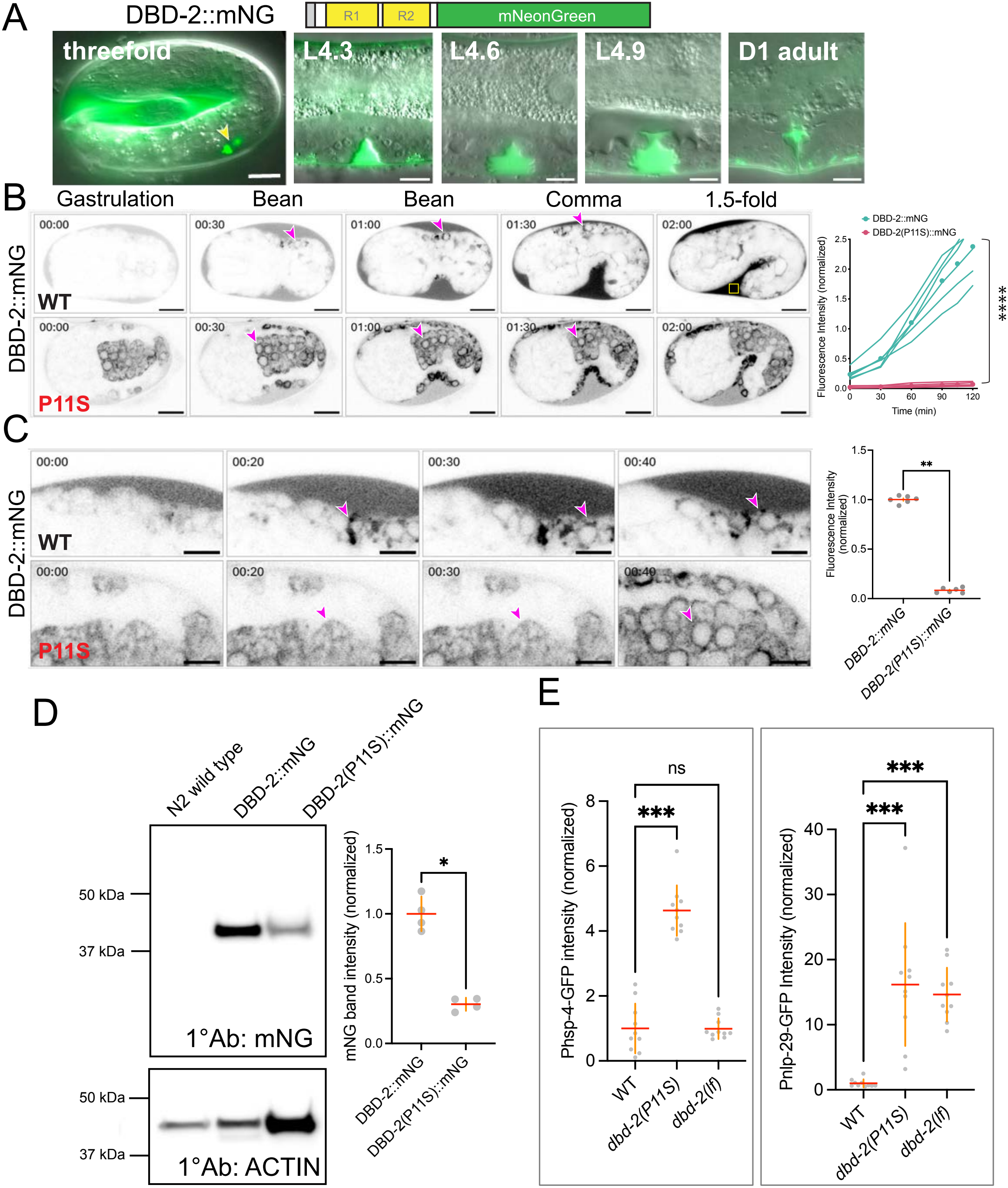
DBD-2 secretion and localization are altered by P11S. A. Top, Schematic of DBD-2::mNG [*dbd-2(syb9531)*] fusion protein. Bottom, Localization of DBD-2::mNG in lumenal spaces. Bottom left, fluorescence images of threefold-stage embryos showing diffuse accumulation of DBD-2::mNG in the extraembryonic (perivitelline) space and in coelomocytes (bright puncta, indicated by an arrowhead). Bottom right, fluorescence images of L4-stage vulva showing DBD-2::mNG accumulation in the vulval lumen. Scale, 10 μm. B. Left, Airyscan confocal images of DBD-2::mNG expression in embryos from gastrulation to the 1.5-fold stage. Representative frames from time-lapse imaging show reduced fluorescence, accumulation of DBD-2(P11S)::mNG*(syb9531 ju2187)* in epidermal cells, and loss of perinuclear punctate structures (arrowheads). Scale, 10 μm. Right, quantitation of DBD-2::mNG fluorescence over time in wild-type and P11S embryos, plotted as arbitrary units (AU) against time (min) after gastrulation. (n = 5). Statistics, two-way ANOVA with a mixed-effects model and Geisser-Greenhouse correction; P < 0.0001 at all time points. C. Left, Localization of DBD-2::mNG(*syb9531*) and DBD-2(P11S)::mNG(*syb9531 ju2187*) in the embryonic epidermis. Enlarged insets from representative Airyscan confocal time-lapse frames show punctate DBD-2::mNG in wild-type embryos (arrowheads) In contrast, DBD-2(P11S)::mNG accumulates in tubular perinuclear structures (arrowheads), consistent with ER accumulation. Frames were acquired every 10 min. Scale, 5 μm. Right, quantitation of extraembryonic DBD-2::mNG fluorescence intensity in wild-type and P11S embryos at comma stage. Fluorescence intensity was measured within a 2 x 2 μm ROI, as indicated in panel B. Statistics, Welch’s t-test; ****, P < 0.0001. D. Western blots of mixed stage whole worm lysates show a single DBD-2::mNG band of ∼40 kDa consistent with a predicted m.w. of 40.8 kDa without glycosylation or disulfide bond formation, i.e.13.6 kDa (DBD-2 after SP cleavage) + 27.2 kDa (3xGAS::mNG). DBD-2(P11S)::mNG levels were significantly reduced (normalized to actin). Statistics, Mann-Whitney test, n = 4 biological replicates. E. P*nlp-29*-GFP and P*hsp-4*-GFP reporter expression in *dbd-2(e817gf[P11S])* and *dbd-2(cc3564lf[F4opal])*. n =10 animals per genotype. Representative images and quantitation. Reporter intensity was measured over the entire body at 10 x magnification and normalized to WT. Statistics, Kruskal-Wallis test; ****, P < 0.001; ns, not significant.

To address how the P11S change affected DBD-2 localization, we edited this mutation into the DBD-2::mNG background. In our initial editing, we generated a homozygous P11S allele, *ju2187*. A subsequent round of CRISPR injections generated multiple independent P11S-edited lines; however, attempts to homozygose these edits after outcrossing to N2 wild type were unsuccessful, possibly reflecting slight differences in background. Although homozygous DBD-2(P11S)::mNG [*dbd-2(syb9531 ju2187)*] animals displayed body lengths comparable to *dbd-2(e817)* homozygotes (**Fig S5A**), heterozygous DBD-2(P11S)::mNG [*dbd-2(syb9531 ju2315)*] animals had significantly reduced body length compared DBD-2(P11S)::mNG [*dbd-2(syb9531 ju2187)*] (**Fig S5A**). For simplicity, we refer to both *dbd-2(syb9531 ju2187)* and *dbd-2(syb9531 ju2315)* mutant products as DBD-2(P11S)::mNG, with specific genotypes indicated where relevant. Both *ju2187* and *ju2315* alleles of DBD-2(P11S)::mNG displayed fluorescence, but this was reduced compared to DBD-2::mNG (**Fig 4B; Supplementary Videos 3,4**), suggesting DBD-2(P11S)::mNG mutant protein can be secreted at low levels. Within embryonic epidermal cells, DBD-2(P11S)::mNG was not punctate but localized to cytoplasmic or perinuclear structures (**Fig 4C**). In the adult epidermis, DBD-2(P11S)::mNG fluorescence was strongly reduced compared to DBD-2::mNG (**Fig S4D**) but remained weakly visible in the epidermis and in the aECM. Bulk DBD-2(P11S)::mNG levels were significantly reduced as measured by western blotting (**Fig 4D**).

Epidermal disruption and proteotoxic stresses can trigger induction of the epidermal antimicrobial peptide *nlp-29* (Pujol et al., 2008) and/or the unfolded protein response (Urano et al., 2002). *dbd-2(P11S)* and *dbd-2(lf)* mutants both displayed significantly elevated P*nlp-29*-GFP (**Fig 4E**), consistent with their defects in the skin permeability barrier. In contrast, *dbd-2(P11S)* but not *dbd-2(lf)* mutants displayed elevated expression of the ER stress sensor P*hsp-4-*GFP (**Fig 4E**). These observations suggest the DBD-2(P11S) triggers ER stress independent of impaired skin barrier integrity.

### DBD-2(P11S)::mNG accumulates in the endoplasmic reticulum (ER) and exhibits altered association with ER protein-translocation machinery

Within embryonic epidermal cells, DBD-2(P11S)::mNG was not seen in the punctate pattern observed for wild-type DBD-2::mNG (**Supplementary Videos 1 and 2**) but instead accumulated in cytoplasmic and perinuclear structures (**Fig 4B,C**; **Supplementary Videos 3 and 4**). To determine the subcellular compartments associated with the mutant protein, we performed colocalization analyses with endogenously tagged markers for ER (TRAM-1 and TRAP-2) (Rolls et al., 2002), trans-Golgi (GOLG-4) (Cao et al., 2024), and lysosomes (CTNS-1) (Yu et al., 2008) (Njume et al., 2022). . Both wild-type and P11S mutant DBD-2::mNG partially colocalized with ER markers TRAM-1::mSc and TRAP-2::mSc. DBD-2(P11S)::mNG showed reduced colocalization with TRAM-1:mSc and increased colocalization with TRAP-2::mSc relative to wild-type DBD-2::mNG, suggesting DBD-2(P11S)::mNG proteins have an altered distribution within the ER (**Fig 5A**). Wild type DBD-2::mNG, but not DBD-2(P11S)::mNG, partially colocalized with GOLG-4::mSc, suggesting that DBD-2(P11S) mutant proteins may be less efficiently transported to or retained by the Golgi compartment (**Fig 5A**). Neither wild-type DBD-2::mNG nor DBD-2(P11S)::mNG showed significant colocalization with CTNS-1::mSc.

**Figure 5.**
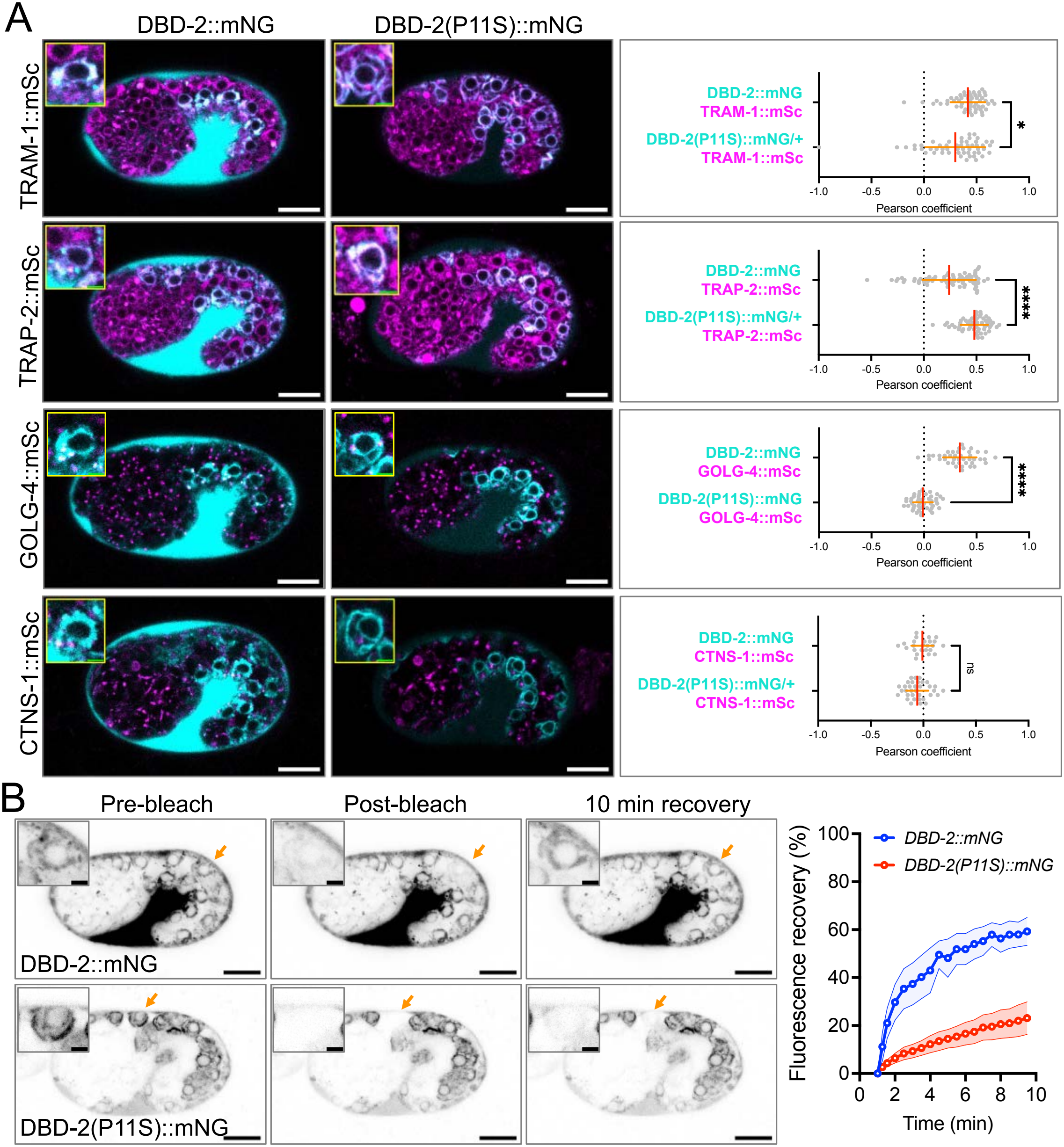
DBD-2(P11S)::mNG accumulates in the ER and exhibits reduced intracellular mobility. A. Left, single optical sections showing DBD-2::mNG*(syb9531)* and DBD-2(P11S)::mNG*(syb9531; ju2187)* with organelle markers: ER, TRAM-1::mSc*(syb11282)* and TRAP-2::mSc(*syb11287*); Golgi, GOLG-4::mSc(*syb6547*); and lysosomes, CTNS-1::mSc(*syb5270*). Images show colocalization of wild-type DBD-2::mNG and mutant DBD-2(P11S)::mNG relative to the respective organelle markers. Scale bar, 10 μm. Insets show a single nucleus within the lateral seam-cell row that follows the curvature of the embryo highlighting the localization of wild-type and P11S mutant DBD-2::mNG relative to organelle markers. Scale, 2 μm. Right, Pearson’s correlation coefficients for colocalization of wild-type and P11S mutant DBD-2 with organelle markers. Pearson’s r ranges from −1 (negative correlation) to +1 (positive correlation). Statistics, Mann-Whitney test; ns, not significant; * P < 0.05; **** P < 0.0001. B. Left, projections of three optical sections, each 0.5 μm apart, acquired using a confocal microscope (LSM800) showing FRAP analysis of DBD-2::mNG*(syb9531)* and DBD-2(P11S)::mNG*(syb9531 ju2187)*. From left to right, images of pre-bleach, post-bleach, and 10 min recovery time points. The photobleached region is indicated by the orange arrow. Scale bar, 10 μm. Insets show photobleached regions before bleaching, immediately after bleaching, and after 10 min recovery. Scale bar, 2 μm. Right, percent fluorescence recovery over time, mean ± SEM. DBD-2(P11S)::mNG showed reduced recovery compared with wild-type DBD-2::mNG (P < 0.0001 by nonlinear regression and F test).

Signal peptides direct nascent secreted proteins to the ER through coordinated interactions with the signal recognition particle (SRP) (Akopian et al., 2013), the Sec61 translocon (Itskanov and Park, 2023), and the signal peptidase complex (SPC) (Liaci and Forster, 2021). The hydrophobic h-region of the SP is a key determinant of SRP recognition and engagement with the ER translocation machinery. We hypothesized that P11S might alter the interaction of the DBD-2 SP with the ER translocation and processing machinery. To test this hypothesis, we performed fluorescence recovery after photobleaching (FRAP) in DBD-2::mNG and DBD-2(P11S)::mNG animals. We photobleached the regions encompassing the perinuclear and punctate mNG fluorescence around a single nucleus and monitored fluorescence recovery over time. DBD-2(P11S)::mNG showed significantly reduced fluorescence recovery compared with wild type DBD-2::mNG such that at the end of the 10 min recovery period, wild-type DBD-2 recovered nearly 60% of the pre-bleach fluorescence, whereas DBD-2(P11S) recovered ∼20% (**Fig 5B**). These data suggest that DBD-2(P11S) may become trapped or have reduced mobility within the ER.

### DBD-2(P11S) phenotypes and secretion defects are suppressed by missense mutations in signal peptidase catalytic subunit SEC-11

To identify factors interacting with DBD-2(P11S) we screened for EMS-induced suppressors of the *dbd-2(P11S)* body length defect (**Fig 6A**). Genetic mapping and whole genome sequencing of the suppressor *ju2195* (see Methods) revealed a G>A substitution in *sec-11*, the *C. elegans* ortholog of the signal peptidase complex catalytic subunit SEC11C (Evans et al., 1986; Liaci et al., 2021). The *ju2195* allele resulted in a Met159Ile (M159I) amino acid change in the C-terminal region of SEC-11 (**Fig 6B, C**). We edited the M159I substitution in the wild-type background, denoted *sec-11(ju2318)*, and found that this equivalently suppressed body length defects of *dbd-2(P11S)* (**Fig 6A**). We also identified an identical G>A substitution *sec-11(ju2314)* in an independent screen for suppression of *dbd-2(P11S) gmap-1(0)* Dpy phenotypes (**Fig S5B**; see Methods). We also identified two independent suppressors with Val177Phe (V177F) change in the SEC-11 C-terminus (**Fig 6B, S5C**). In a *dbd-2(+)* background the *sec-11* suppressor mutants were fully viable and fertile. In contrast, a premature stop codon mutation *sec-11(ju2345[K2ochre])* introduced by genome editing caused highly penetrant early larval lethality (**Fig S5D**). Taken together, these results indicate missense alterations in *sec-11* suppress body morphology phenotypes due to DBD-2(P11S).

**Figure 6.**
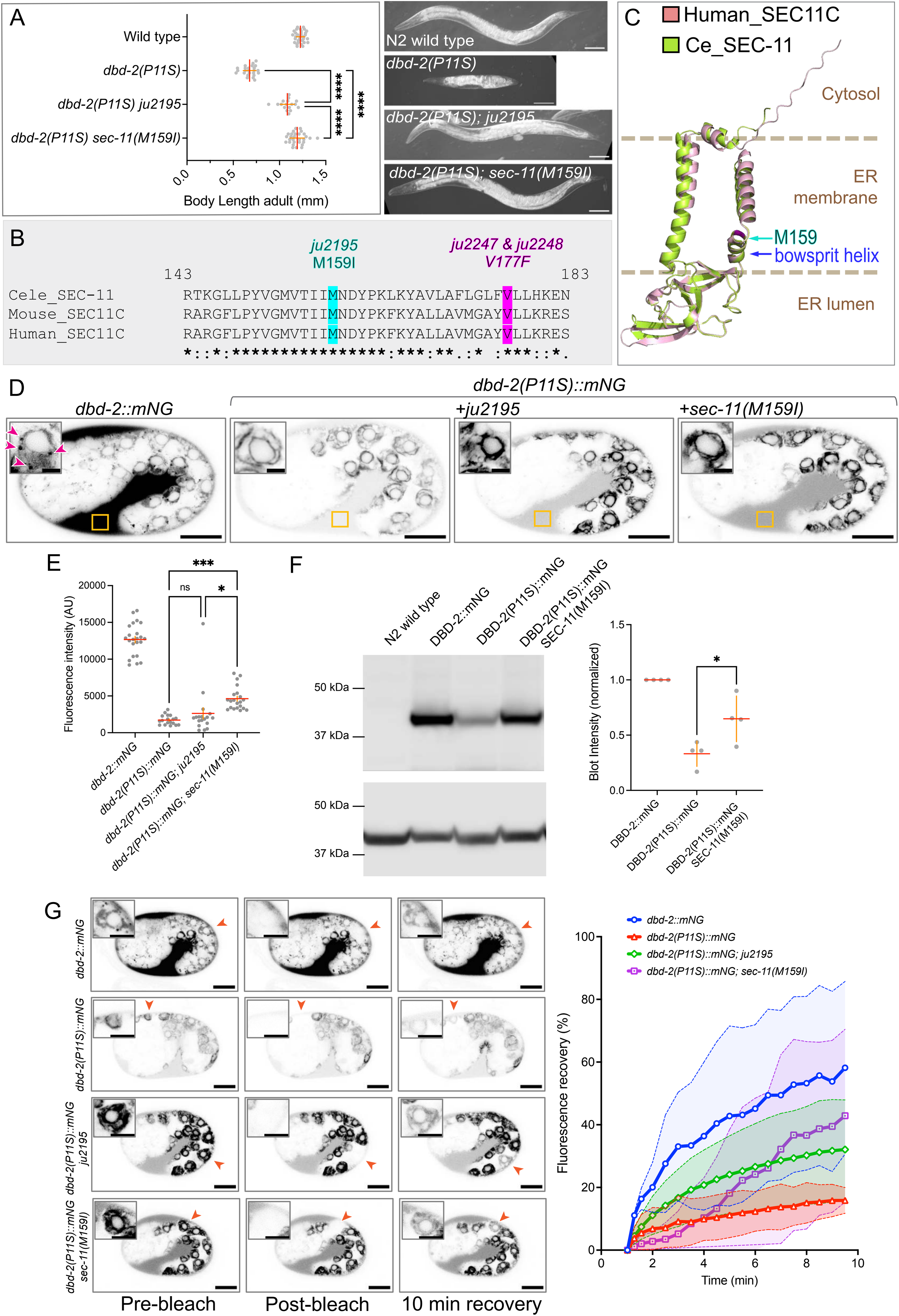
SEC-11 C-terminal mutations partially rescue DBD-2(P11S) defects. A. Left, quantitation of body length in wild type, *dbd-2(e817[P11S])*, *dbd-2(e817); sec-11(ju2195)*, and *dbd-2(ju2316[P11S]); sec-11(ju2318[M159I])*. Statistics, one-way ANOVA with Dunnett’s multiple comparisons test; **** P < 0.0001. Right, representative brightfield images showing body morphology of wild type, *dbd-2(e817gf[P11S])*, *dbd-2(e817gf); sec-11(ju2195)*, and *dbd-2(ju2316gf[P11S]); sec-11(ju2318[M159I])* animals at day 1 adult stage, 10 x magnification. Scale bar, 100 μm. B. SEC-11 C-terminal sequence alignment showing conservation of the C-terminal segment and residues M159 and V177 mutated in suppressors. C. Structures of *C. elegans* SEC-11 (green, Alphafold) and human SEC11C (pink, SPC-C in signal peptidase complex; PDB ID: 7P2Q), superimposed using PyMOL. Locations of *C. elegans* M159 and bowsprit helix are indicated (arrows). The approximate cytoplasmic, ER membrane, and ER lumenal regions and are indicated based on the structure of substrate-bound SEC11 (Manuel Liaci et al., 2026). D,E. Images and quantitation of extraembryonic DBD-2::mNG fluorescence intensity in *dbd-2::mNG(syb9531)*, *dbd-2::mNG(syb9531 ju2187[P11S])*, *dbd-2::mNG(syb9531 ju2187[P11S]); sec-11(ju2195)*, and *dbd-2::mNG(syb9531 ju2315[P11S]); sec-11(ju2318[M159I))* embryos at comma stage. Images are maximum intensity projections of 9 x 0.5 μm Airyscan sections. Fluorescence intensity was measured within a 2 x 2 μm ROI (boxes) in extraembryonic space. Statistics, Kruskal-Wallis test and Dunn’s multiple comparisons test; *, P < 0.05; ***, P < 0.001. F. Western blot of DBD-2::mNG in wild type (N2), DBD-2::mNG, DBD-2(P11S)::mNG, DBD-2(P11S)::mNG with edited SEC-11(M159I) allele, and the original DBD-2(P11S)::mNG suppressor isolate *ju2195*. Upper panel blotted with anti-mNG antibody, lower panel blotted with anti-actin. Quantitation of DBD-2::mNG band intensity normalized to actin, n = 4 biological replicates. Statistics, Kruskal-Wallis test. G. FRAP analysis in epidermal secretory pathway. Left, projections of 3 x 0.5 μm confocal sections of *dbd-2::mNG(syb9531)*, *dbd-2::mNG(syb9531 ju2187[P11S])*, *dbd-2::mNG(syb9531 ju2187[P11S]); sec-11(ju2195)*, and *dbd-2::mNG(syb9531; ju2315[P11S]); sec-11(ju2318[M159I])* embryos. Images show pre-bleach, post-bleach, and 10 min recovery time points. The photobleached cell is indicated by the orange arrowheads. Scale bar, 10 μm. Insets, scale bar, 2 μm. Right, % fluorescence recovery over time. Shaded areas represent standard errors. Compared with wild-type DBD-2::mNG, DBD-2(P11S)::mNG showed reduced fluorescence recovery which was partially restored in *sec-11(M159I)* backgrounds.

To assess whether the *sec-11(M159I)* suppressor affected secretion of DBD-2(P11S) we measured DBD-2(P11S)::mNG in the extra-embryonic space in *sec-11(M159I)* backgrounds. Secretion of DBD-2(P11S) mutant protein was significantly elevated in *sec-11(M159I)* backgrounds, though it was not restored to wild-type levels (**Fig 6D,E**).

Additionally, in *sec-11(M159I)* backgrounds DBD-2(P11S)::mNG mutant protein remained enriched in cytoplasmic and perinuclear structures (insets in **Fig 6D**). We next examined bulk DBD-2::mNG by Western blotting and found that *sec-11(M159I)* significantly restored DBD-2 levels (**Fig 6F**). Finally, we addressed whether SEC-11(M159I) affected the mobility of DBD-2::mNG at the ER using FRAP on DBD-2::mNG and DBD-2(P11S)::mNG. SEC-11(M159I) significantly increased the mobility of the DBD-2(P11S)::mNG mutant at the ER, although it did not restore its mobility to that of wild-type DBD-2::mNG (**Fig 6G**). Overall, these findings indicate that SEC-11(M159I) reverts DBD-2(P11S) body morphology defects and partially restores DBD-2(P11S)::mNG secretion and mobility.

### Role of h-region Proline and Local Sequence Context in DBD-2 Secretion

The suppressor SEC-11(M159I) affects the C-terminal region of SEC-11, implicated in stabilization of signal peptides (Liaci et al., 2021). Recent structural studies of the mammalian SPC show that signal peptides adopt distinct conformations as they engage the SPC: the SP’s hydrophobic h-region resides within the ER membrane, while the c-region is positioned toward the catalytic site (Chung et al., 2026). The transition from the h-region to the c-region of the SP is facilitated by residues at the −6 to −4 positions relative to the SP cleavage site, which are enriched in Pro residues (von Heijne, 1985). In the substrate-bound SPC structure the residue at position −6 (equivalent to Pro11 in DBD-2) is at the boundary between the h-region and c-region; Pro at this position is predicted to break the α-helical conformation of the SP, allowing the c-region to adopt a β-strand-like conformation within the SP-binding groove (Manuel Liaci et al., 2026).

These observations led us to hypothesize that the DBD-2 Pro11 residue at position −6 may promote a local kink at the h- to c-region boundary. We therefore used gene editing to delete Pro11 or replace it with alanine or glycine (denoted DBD-2(ΔP11), DBD-2(P11A), and DBD-2(P11G), respectively) in N2 and in DBD-2::mNG backgrounds. ΔP mutants displayed strongly reduced body length comparable to DBD-2(P11S) mutants, whereas P11A and P11G mutants displayed milder reduction in body length (**Fig 7A,B**). Analysis of the effects of these substitutions on extraembryonic mNG signal revealed that DBD-2(P11G)::mNG had significantly higher extraembryonic signal than the P11S, P11A, or DBD-2(ΔP) mutant versions, although it remained below wild-type levels (**Fig 7C,D**). P11A and P11G also restored the enriched DBD-2::mNG signal around the nucleus, resembling DBD-2::mNG localization in the *sec-11(ju2195)* suppressor background, but neither restored the characteristic punctate pattern (see insets in **Fig 7C**).

**Figure 7.**
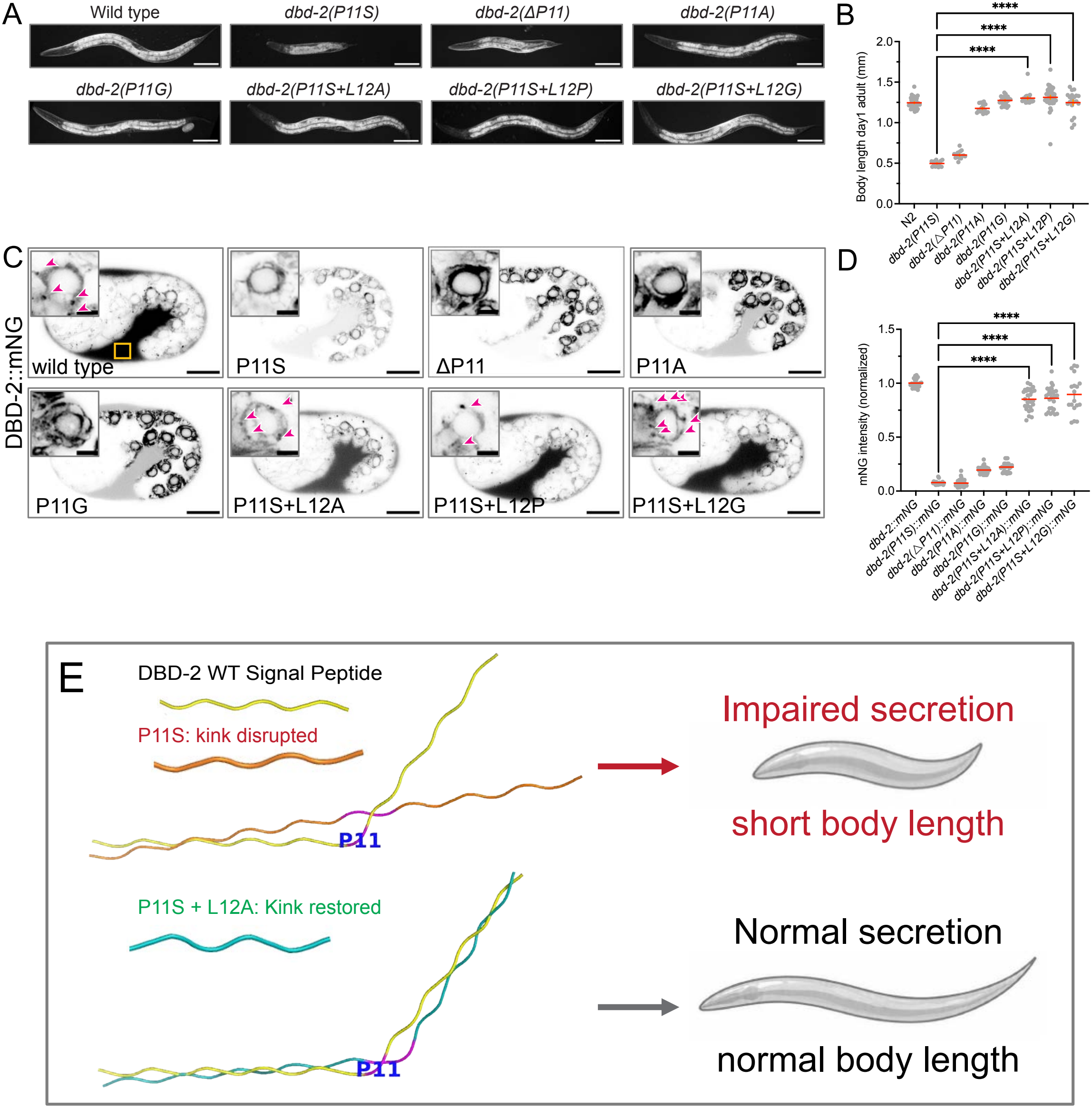
Signal Sequence Context at Pro11 Influences DBD-2 Secretion and Function. A. Representative brightfield images showing body morphology of wild type, DBD-2(P11S), DBD-2(ΔP), DBD-2(P11A), DBD-2(P11G), DBD-2(P11S+L12A), DBD-2(P11S+L12P), and DBD-2(P11S+L12G) SP mutations in wild type N2 background at L4 stage, 10 x magnification. Strain genotypes are in Table S1. Scale bar, 100 μm. B. Quantitation of body length in wild type N2 backgrounds, L4 stage. The short body length of *dbd-2(P11S)* mutants is fully suppressed by mutation of L12 to A,P or G. Statistics, Kruskal-Wallis test with Dunn’s multiple comparison test; ****, P < 0.0001. C. Projections of 9 x 0.5 μm Airyscan sections showing DBD-2::mNG in wild type and DBD-2(P11S), DBD-2(ΔP), DBD-2(P11A), DBD-2(P11G), DBD-2(P11S+L12A), DBD-2(P11S+L12P), and DBD-2(P11S+L12G) mutants. DBD-2(P11S)::mNG fluorescence in the extraembryonic lumen was reduced compared with wild-type DBD-2::mNG. Similar secretion defects were observed in DBD-2(ΔP)::mNG; significantly increased secretion similar to the *ju2195* suppressor background was observed in DBD-2(P11A)::mNG and DBD-2(P11G)::mNG; and significantly increased secretion similar to wild type was observed in DBD-2(P11S+L12A)::mNG, DBD-2(P11S+L12P)::mNG, and DBD-2(P11S+L12G)::mNG. Scale bar, 10 μm. Insets show a single lateral seam cell. Wild-type DBD-2::mNG, DBD-2(P11S+L12A)::mNG, DBD-2(P11S+L12P)::mNG, and DBD-2(P11S+L12G)::mNG form punctate structures (arrowheads). In contrast, DBD-2(P11S)::mNG and DBD-2(ΔP)::mNG accumulated in tubular structures around the seam cell nucleus, consistent with ER retention. Increased localization to tubular structures was observed in DBD-2(P11A)::mNG and DBD-2(P11G)::mNG, consistent with partial DBD-2 secretion. Scale bar, 2 µm. D. Quantitation of extraembryonic DBD-2::mNG fluorescence intensity in wild type, DBD-2(P11S), DBD-2(ΔP), DBD-2(P11A), DBD-2(P11G), DBD-2(P11S+L12A), DBD-2(P11S+L12P), and DBD-2(P11S+L12G) embryos at the comma stage. Fluorescence intensity was measured within a 2 x 2 μm ROI, indicated in panel D wild type. Statistics, one-way ANOVA and Šidák’s multiple comparison test; ****, P < 0.0001. E. Model for effects of local sequence flexibility on DBD-2 signal peptide processing and secretion and resulting body morphology. The wild type DBD-2 SP is predicted to form a kink at P11 between the h- and c-regions. The P11S mutants disrupt the SP kink, leading to impaired secretion and short body length. Introduction of kink-restoring mutations such as L12A allows normal secretion and body length.

To further test whether introducing a residue predicted to promote local conformational flexibility could compensate for DBD-2(P11S) defects, we mutated L12 to alanine, proline, or glycine, in the DBD-2(P11S) background, resulting in DBD-2(P11S+L12A), DBD-2(P11S+L12P), and DBD-2(P11S+L12G), respectively. All three L12 substitutions suppressed body length and morphology phenotypes of P11S mutants; P11S+L12P and P11S+L12G restored body length more effectively than P11S+L12A (**Fig 7A,B**). In the DBD-2(P11S)::mNG background all three L12 substitutions elevated extraembryonic mNG to levels comparable to wild type (**Fig 7C,D**). The L12 substitutions in the P11S background restored DBD-2 intracellular puncta, consistent with improved trafficking of DBD-2::mNG into the Golgi or other compartments. Overall DBD-2(P11S+L12G)::mNG most resembled normal DBD-2::mNG in its punctate localization (see insets in **Fig 7C**).

Loss of Pro11, as in the P11S or ΔP mutant, severely compromises SP function, whereas replacement with small residues as in P11A or P11G can largely retain normal SP function. The relatively normal secretion of P11S+L12G suggests increased local conformational flexibility in the SP can compensate for absence of Pro11. These findings further suggest that the SEC-11(M159I) suppressor alters SP-SPC interactions to facilitate the conformational transition of the DBD-2 P11S SP, thereby compensating for the P11S defect (**Fig 7E**).

## Discussion

This investigation sheds light on the function and expression of DBD-2, the first member of the widespread but mysterious DB domain family to be subject to detailed analysis.

We find *dpy-25(e817)* causes a missense change in the signal peptide of DBD-2, resulting in its impaired secretion and accumulation in intracellular compartments. DBD-2(P11S) alters localization of other ECM proteins, potentially explaining its severe defects in organismal morphology. Conversely, loss of function in *dbd-2* impairs the skin permeability barrier, revealing the first known function of a protein defined solely by its DB domain. Using suppressor screening, we find that altered function of the SEC-11 signal peptidase subunit can substantially restore normal function to DBD-2(P11S), revealing flexibility in the interaction between signal peptides and the peptidase complex.

### The DB domain protein family

DBD-2 is a member of the widely conserved DB domain (or DB module) containing protein family. DB domains are defined by 12 conserved Cys residues in 2 groups of 6. The Cys repeats of DB domains are related to cysteine rich repeats found in vertebrate RECK (<u>Re</u>version-inducing <u>C</u>ys-rich protein with <u>K</u>azal motifs) (Pei et al., 2024). The RECK Cys-rich repeat (also known as CC domain) forms a compact 4-helix core linked by 3 conserved disulfide bonds with a high degree of variation at other residue positions (Chang et al., 2020). DB domains comprise a tandem pair of Cys-rich repeats and are likewise predicted to form a compact domain with 6 disulfide bonds. RECK Cys-rich repeats are glycosylated (Simizu et al., 2005) and interact with Wnt proteins (Qi et al., 2023; Vallon et al., 2018). Like RECK Cys-rich repeats, DB domains are highly variable in sequence apart from their Cys residues.

DB domain containing proteins appear particularly prominent in nematodes (InterPro). A subfamily of DB domain proteins also containing immunoglobulin domains and FNIII repeats is found in nematodes and arthropods, including *C. elegans* IGDB-2, loss of function mutations in which were isolated as suppressors of *daf-6*/Patched-Related glial morphogenesis phenotypes (Wang et al., 2017). Drosophila encodes an IGDB-2-like protein, CG17839, detected in cell surface profiling of olfactory neurons and implicated in their targeting (Li et al., 2020). The functions of the DB domains in IGDB-2 or CG17839 are unknown.

Overall, the in vivo functions of DB domains remain poorly understood. However, some insight may be provided by the *C. elegans* sex determination protein HER-1 (Hamaoka et al., 2004) which contains two Cys-rich repeats distantly related to RECK Cys-rich repeats and DB domains (Chang et al., 2020; Pei et al., 2024). HER-1 is thought to act as a secreted protein that either directly or indirectly inactivates the TRA-2 transmembrane receptor, promoting male development in XO animals (Kuwabara et al., 1992). HER-1 orthologs are found in most nematodes, yet the role of HER-1 in sex determination may be less conserved as it is mutated in *C. elegans*’ sister species *C. inopinata* (Kanzaki et al., 2018). Mutational (Perry et al., 1994) and evolutionary (Streit et al., 1999) analyses suggest the Cys residues in HER-1 are essential for its function. It remains unclear if DBD-2 or other DB domain proteins play similar cell-cell signaling functions.

### Function and localization of DBD-2

Our analysis suggests DBD-2 functions in the skin permeability barrier. Like other previously described permeability barrier mutants such as alkylglycerol monooxygenase *agmo-1* (Loer et al., 2015) or GM2AP *gmap-1* (Njume et al., 2022), *dbd-2(lf)* mutants were morphologically almost normal as young adults but were extremely sensitive to incubation in hypotonic solution. Unlike *agmo-1* or *gmap-1* null mutants, *dbd-2* mutants also displayed vulval rupture starting with onset of egg laying. DBD-2 was highly expressed in vulval aECM, so it may be specifically required for such aECM to withstand deformation due to egg laying. Our analysis of *dbd-2(lf)* mutant L4 and dauer larvae suggest DBD-2 promotes barrier function at multiple stages, possibly acting in parallel to GMAP-1.

DBD-2::mNG is secreted starting early during epidermal differentiation and accumulates in the extraembryonic space inside the eggshell prior to formation of the mature epidermis. Our analysis suggests DBD-2 is secreted prior to incorporation into matrix, like embryo-specific collagens such as DPY-17 (Birnbaum et al., 2023). Permeability barrier function in the embryo develops concomitant with aECM deposition and epicuticle formation (Sundaram and Pujol, 2024), and it remains unclear why DBD-2 is secreted several hours earlier. Unlike other enzymes implicated in barrier function such as AGMO-1 or GMAP-1, DBD-2 lacks enzymatic domains, suggesting it might play a structural or signaling role in the barrier. Intriguingly, *dbd-2* expression is upregulated in response to oxidative stress (Shin et al., 2011), suggesting its role may be actively regulated.

The accumulation of DBD-2 in extraembryonic and lumenal spaces raises the question of whether it is normally released into the environment. Some DB domain proteins have been found in the excretory-secretory product (ESP) proteomes of animal and plant parasitic nematodes (Armstrong et al., 2014; Cuesta-Astroz et al., 2017; Gahoi et al., 2019; Macharia et al., 2023; Wang et al., 2013). DB domain proteins have also been found in environmental extracellular vesicles (EVs) made by nematodes (Tzelos et al., 2016). ESPs are generally thought to modulate host immune responses (Okakpu and Dillman, 2022). As the function of environmentally released DB domain proteins remains unknown, *C. elegans* DBD-2 may be a tractable model for parasitic nematode DB domain proteins.

### Gain-of-function effects of DBD-2(P11S) signal peptide mutant

In the many forward genetic screens for body morphology phenotypes in *C. elegans*, the *dpy-25(gf)* allele has apparently been recovered only once. Such signal peptide mutations may be rare compared to other Dpy mutants that affect collagens, which are susceptible to loss or gain of function in their cleavage sites or in their Gly-X-Y repeats. It is unclear why introduction of a Ser residue in the DBD-2 SP is especially deleterious as the SPs of some other DB domain proteins contain Ser or Thr residues in this position. Overall, the aECM defects of *dbd-2(e817)* most resembled those of ‘furrow collagen’ mutants (McMahon et al., 2003; Ragle et al., 2026) suggesting DBD-2(P11S) might preferentially affect collagens involved in furrow morphogenesis. *dbd-2* transcripts are highly expressed in the epidermis and oscillate in larval development, peaking at a similar phase angle to transcripts of furrow-localized collagens (Meeuse et al., 2023).

Potentially, collagens and other proteins secreted in this time window may be especially sensitive to disruption by DBD-2(P11S). We have shown that the P11S mutation causes a dominant gain of function that interferes with secretion or localization of DBD-2 and of other proteins. The severe phenotypes caused by P11S are notable as this change is predicted to have a relatively subtle effect on hydrophobicity of the h-domain (Gutierrez Guarnizo et al., 2023). In other proteins, mutations in the SP h-region can disrupt SRP binding, leading to failure in translocation and protein or RNA degradation (Karamyshev et al., 2014). Degradation of *dbd-2* mRNA might account for the reduced levels of DBD-2(P11S)::mNG but would not account for the gain of function effects of P11S. Unexpectedly, although *dbd-2(P11S)* severely reduces DBD-2 levels, *dbd-2(P11S)* mutants do not display strong *dbd-2(lf)* phenotypes. We consider two possible explanations. First, body morphology mutants can cause phenotypic suppression of unrelated phenotypes, possibly via upregulation of stress response pathways (Nishiwaki and Miwa, 1998); the severe Dpy phenotypes of *dbd-2(P11S)* may induce stress responses that ameliorate defects in barrier function. A second possibility is that some functions of DBD-2 do not require entry into the secretory pathway, or that residual DBD-2(P11S) secreted by a non-canonical mechanism may be sufficient to confer normal function.

### Interaction between DBD-2 SP and signal peptidase subunit SEC-11

Screens for suppression of the DBD-2(P11S) phenotypes recovered two independent missense alterations M159I and V177F of the signal peptidase catalytic subunit SEC-11. *C. elegans sec-11* is essential for viability, yet the suppressor alleles had largely normal viability and fertility, suggesting they may cause partial loss or gain of function. Strikingly, both suppressor alleles affect the SEC-11 C-terminus, a highly conserved region that appears to be conformationally flexible but which was not resolved in initial CryoEM studies (Liaci et al., 2021). Studies in yeast suggest the C-terminus is not essential for SEC11 function but contributes to stabilization of suboptimal substrates (Chung et al., 2026). More recent structures of the substrate-bound complex indicate that the C-terminus traverses the ER membrane and directly interacts with substrate SPs via the ‘bowsprit’ helix (Manuel Liaci et al., 2026). Indeed, the M159 residue is located within or adjacent to the bowsprit helix near gatekeeper residues that interact directly with the translocating SP. Our analysis does not resolve if the M159I change alters a direct interaction with SPs or whether it more indirectly stabilizes substrates such as DBD-2(P11S). Our findings indicate the M159I substitution does not completely restore secretion of DBD-2(P11S). Instead, it may reduce an aberrant interaction of the DBD-2(P11S) mutant with the SPC, thereby improving its release from ER membrane and enhancing secretion.

### Implications for human SP pathogenic variants

Our analysis illustrates the complex effects of SP mutations on protein function. Overall, the dominant phenotypes of DBD-2(P11S) mutants appear to reflect proteotoxicity due to chronic protein mislocalization (Hegde and Zavodszky, 2019). Speculatively, accumulation of uncleaved DBD-2 in the ER membrane could interfere with the ER translocation machinery. Among the many human diseases caused by SP mutations, several display genetic dominance that cannot be explained by haploinsufficiency. For example, insulin R6C causes neonatal diabetes (Guo et al., 2014). Insulin R6C is not translocated into ER but accumulates in a juxtanuclear compartment where it causes cytotoxicity and cell death. Although R6C was initially considered to cause a dominant gain of function in insulin (Guo et al., 2014), more recent studies are consistent with it being a recessive variant with widespread effects on translation and ER-related pathways (Tong et al., 2026). Mutations in the h-region of the renin SP are also a common cause of autosomal dominant tubulointerstitial kidney disease (Zivna et al., 2020). SP h-region mutations causing protein mislocalization have been observed for parathyroid hormone (Karaplis et al., 1995) and type V collagen (Symoens et al., 2009) yet the cellular mechanisms of proteotoxicity overall remain unclear. Further analysis of the DBD-2(P11S) suppressors could provide a genetically tractable model for the pathogenic effects of signal peptide variants.

## Supplementary Figure Legends

Supplementary Figure 1. The *dpy-25/dbd-2* genetic region and DBD-2 protein family A. Genetic and physical maps of the *hlh-1-vab-1* interval, ∼0.025 centiMorgans / ∼60 kb, showing transcription units (WormBase).

B. Sequence alignment of DBD-2 orthologs in nematodes, identified via BLASTP of the nr protein database; selected proteins aligning throughout the protein sequence were aligned using EBI Clustal Omega and displayed in MView. The Pro within the SP h-region (red text) is conserved in most *Caenorhabditis* DBD-2 orthologs, but not in orthologs from other nematodes. The predicted SP cleavage site is indicated.

C. Phylogram of the DBD-2 family generated from Clustal alignment in panel B using the EBI Clustal Omega Simple Phylogeny tool.

Supplementary Figure 2. The *C. elegans* DB domain protein family A. Cartoons of *C. elegans* <u>DB</u> <u>d</u>omain (DBD) containing proteins with DB domains (each having 2 Cys repeats) colored yellow. The *C. elegans* genome contains 22 genes encoding proteins with DB domains, including 3 IGDB (Immunoglobulin and DB domain) proteins (IGDB-3 shown). In the other 19 proteins, the DB domain is C-terminal; the N-termini vary in length up to >500 aa. Some DB domain-containing proteins contain an N-terminal 6-Cys motif (green) unrelated to those of the DB domains. HER-1 has two divergent Cys repeats related to RECK Cys repeats (Chang et al., 2020) and to DB domains (Pei et al., 2024). All DB domain proteins contain N-terminal signal peptides (SP, gray); only DBD-2 contains a Pro at the junction of the SP h-and c-regions.

B. Single cell RNAseq of late larvae from the CENGEN project (Taylor et al., 2021) indicates many DB protein family members are highly expressed in epidermis or glial cells. Heat map from CENGEN app (https://cengen.shinyapps.io/CengenApp/).

Supplementary Figure 3. Cuticle defects of *dbd-2(P11S)* and *dbd-2(lf)* mutants A. Quantitation of body length in *dbd-2* and *gmap-1(0)* single and double mutants. n = 5 L4 stage animals per genotype. Statistics, Brown-Forsythe and Welch test; **, P < 0.01.

B. Shed cuticles and molting defects in *dbd-2* mutants. Representative autofluorescent scar-like structures in cuticles shed by *dbd-2(gf)* larvae are indicated by arrows. *dbd-2(P11S)* mutants are often unable to shed cuticles, manifested as ‘wasp-waist’ phenotype (arrow), also seen in *dbd-2(lf)* mutants. *dbd-2(gf)* mutants occasionally are attached to concentric accumulations of shed cuticle (blue arrow).

C. Localization of GMAP-1::mNG and NID-1::mNG in *dbd-2(gf[P11S])* and *dbd-2(lf[F4opal])* adults. Confocal projections. Scales, 10 μm.

D. Embryonic collagen marker DPY-14::mNG showed reduced secretion and enhanced intracellular retention (yellow arrows) in *dbd-2(P11S)* embryos. DPY-14::mNG appeared normal in *dbd-2(lf)* embryos. Lower panels, *dbd-2(P11S)* embryos displayed reduced colocalization of DPY-14::mNG (green) and Golgi marker GOLG-4::mSc (red). Scales, 10 μm. Right panel, quantitation of colocalization from n = 6 embryos. Statistics, t-test with Welch’s correction; **, P < 0.01.

Supplementary Figure 4. DBD-2::mNG expression pattern A. DBD-2::mNG localization to larval and adult cuticles. Images are representative of >10 animals examined per condition.

B. DBD-2::mNG Localization to the gut lumen of a newly hatched L1; localization to shed cuticle; localization to adult male tail fan.

C. Punctate DBD-2::mNG localization in early embryos and extra-embryonic space from gastrulation to bean stage. The faint early gastrulation stage signal is enhanced in the top middle panel (enh).

D. In adults, DBD-2::mNG forms puncta or filaments within the epidermis. DBD-2(P11S)::mNG fluorescence is reduced; middle panel is under the same imaging conditions as wild type, left panel signal is enhanced (enh). Scales, 10 μm.

Supplementary Figure 5. Severity of the DBD-2(P11S) phenotype in wild type and DBD-2::mNG backgrounds and suppression by *sec-11* alleles A. Effects of different *dbd-2(gf[P11S])* alleles on body length in N2 and DBD-2::mNG backgrounds at L4 stage. *dbd-2(ju2315)* data are from heterozygotes. Statistics, one-way ANOVA with Šidák’s multiple-comparison test; ns, not significant; ** P < 0.01; **** P < 0.0001.

B. Specificity of *sec-11(ju2314[M159I]* suppression. *ju2314* was isolated as a suppressor of *dbd-2(cc3558[P11S]) gmap-1(0)* body length defects. In pairwise comparisons *ju2314* specifically suppressed *dbd-2(cc3558[P11S])* phenotypes and did not affect *gmap-1(0)* or alter body length as single mutant. Statistics, one-way ANOVA and Šidák’s multiple comparisons test. ns, not significant. ****, P < 0.0001.

C. Suppression of *dbd-2(gf[P11S])* mutant body length by the *ju2195, ju2247* (original isolate and 1X outcrossed, *ju2247*1* and *ju2248* suppressors at L4 stage. All strains displayed highly significant suppression by ANOVA and Dunnett’s multiple comparison test to *dbd-2(P11S)::mNG* (P < 0.0001).

D. Examples of *sec-11(ju2345[K2ochre])* mutant arrest in early larval stages; mutants display degeneration and/or detachment of epidermis from L1 cuticle (right panel). Homozygotes were identified as non-GFP-expressing progeny of balanced *sec-11(ju2345)/tmC20* heterozygotes. Residual green fluorescent signal is due to autofluorescence in gut and cuticle. Scale, 50 μm.

Supplementary Figure 6. Effects of C16A and ΔR3-L7 mutations on DBD-2::mNG expression and embryonic expression of DBD-2::mSc A. Expression of DBD-2::mNG at comma stage. Introduction of C26A causes loss of function and intracellular retention of DBD-2::mNG in epidermal cells. Scales, 10 μm.

B. Quantitation of mNG fluorescence in extraembryonic space at comma stage. Statistics, one-way ANOVA and Dunnett’s multiple comparison test. ****, P < 0.0001.

C. A DBD-2::mSc knock-in (*syb12270*) displayed faint mSc fluorescence in extra-embryonic space (enhanced on right, enh). Scales, 10 μm.

## Supplementary Videos

Video S1 (Video S1 dbd-2mNG_10fps). Wild type DBD-2::mNG embryonic expression from late gastrulation to 1.75-fold, 2.5 h. DBD-2::mNG is visible in embryonic epidermis secretory pathway (dark puncta) then accumulates in extra-embryonic space. Inverted gray scale. Scale, 10 μm.

Video S2 (Video S2 dbd-2mNG_inset_5fps). Inset showing DBD-2::mNG transiting secretory pathway in epidermal cells. 40 min, late bean to comma stage.

Video S3. (Video S3 dbd-2(P11S)mNG_10fps) DBD-2(P11S)::mNG expression from late gastrulation to 1.75-fold stage, 2.5 h, showing accumulation within epidermal cells. Scale, 10 μm.

Video S4. (Video S4 dbd-2(P11S)mNG_inset_5fps). Inset showing DBD-2(P11S)::mNG in in epidermal cells. 44 min, late bean to comma stage.

## Methods

### C. elegans genetics

*C. elegans* were maintained on Nematode Growth Medium (NGM) agar plates with *E. coli* OP50 as food source, using standard procedures (Brenner, 1974). As wild type reference strains we used N2 Bristol or CGC1. Mutations were confirmed by restriction enzyme digestion of PCR products or by sequencing. Strains were maintained at 20°C unless stated. *dbd-2(P11S)* phenotypes were weaker at 25°C compared to 20°C; at 15°C *dbd-2(P11S)* animals arrested development at various stages. Strain genotypes, oligonucleotide/crRNA/template sequences, and details of new alleles used in this study are in **Tables S1-4**.

### Isolation of *e817* and sequence analysis

The original *dpy-25* strain CB817 contained the linked allele *tra-2(e1875)* (Hodgkin and Barnes, 1991) that was separated from *e817* to generate the outcrossed strain CB3497. The *dpy-25(e817)* lesion was identified by whole genome sequence (WGS) analysis of CB3497 and of a balanced strain CB5009 *let-552(e2542)/e817*. WGS data were generated by BGI Americas and analyzed as described (Park et al., 2024). We confirmed the *e817* (CCA>TCA) lesion by Sanger sequencing of additional strains.

### Gene editing

To assess whether the *e817* mutation identified in WGS was causative, we engineered the C>T mutation into a reference wild-type *C. elegans* strain (CGC1) (Yoshimura et al., 2019) by CRISPR/Cas9 (Arribere et al., 2014). Additional synonymous mutations were introduced to facilitate screening for the desired edit by restriction enzyme digestion, generating *cc3558* (see Tables **S3,S4**). To edit *dbd-2* loss of function mutations, we reasoned that we could efficiently isolate null alleles by editing *e817/e817* Dpy hermaphrodites and genotyping the *dbd-2* locus in F_1_ semi-Dpy progeny, analogous to the strategy used to generate chromosomal deficiencies for the *dpy-25* locus (Chen et al., 1992). Adopting this strategy, we isolated several *dbd-2* null or loss of function alleles by genome editing of either the original *e817* strain or of the edited *dbd-2(P11S gf)* strain.

A DBD-2::mNG C-terminal knock-in *syb9531* and DBD-2::mSc C-terminal knock-in allele *syb12270* were generated by SunyBiotech (Fuzhou, China). Both *dbd-2(syb9531)* and *dbd-2(syb12270)* knock-in animals were viable as homozygotes, exhibited similar expression patterns during embryonic development, showed no overt morphological defects and displayed normal survival in hypotonic solution. DBD-2::mSc exhibited higher levels of accumulation in the secretory pathway during development and was also rapidly photobleached and was not characterized further. We edited the *dbd-2(syb9531)* strain to create DBD-2(P11S)::mNG *ju2187* and *ju2315*. Both the alleles caused severe Dpy phenotypes (**Fig S5A**); however, *ju2315* homozygotes were inviable and hence *ju2315* was maintained in heterozygous state. To study the impact of local sequence flexibility on SP processing and secretion, missense changes were introduced around the P11 residue using CRISPR/Cas9 (see **Table S3, S4**). Additional synonymous mutations were introduced to facilitate screening for the desired edit by restriction enzyme digestion. Sequences are in **Tables S3, S4**.

### Suppressor screens

Three independent screens were conducted for suppression of Dpy phenotypes in the strains *dbd-2(e817 gf), dbd-2(syb9531; ju2187),* and *dbd-2(e817); gmap-1(ulb13)* respectively. In the first screen *dbd-2(e817)* worms were exposed to ∼25 mM EMS for 4 h. A lower EMS concentration than the standard 50 mM was used because of the reduced health of *dbd-2(e817)* animals. Following mutagenesis, ∼1,600 P_0_ animals were transferred to seeded nematode growth medium (NGM) plates, with 20 animals per plate. Approximately 50,000 haploid genomes were screened, resulting in the isolation of one suppressor, *ju2195*. A second EMS suppressor screen was performed using *dbd-2(syb9531 ju2187)* animals. Approximately 120,000 haploid genomes were screened, yielding 14 suppressors, two of which (*ju2247* in CZ31484 and *ju2248* in C31485) contain V177F changes in *sec-11.* Analysis of flanking SNPs in these strains indicated these were independent isolates. A third EMS screen was performed using *dbd-2(cc3558); gmap-1(ulb13)* animals. Approximately 16,500 haploid genomes were screened, resulting in the isolation of two suppressors: *ju2313,* a *dbd-2* intragenic revertant that changed the P11S substitution to P11L; and *ju2314,* a G>A substitution identical to the *sec-11* mutation identified in *ju2195*.

### Outcrossing of isolated suppressors

To assess the effects of the *ju2195* suppressor in untagged and mNG-tagged DBD-2(P11S) backgrounds, the suppressor was outcrossed separately to N2 and *dbd-2::mNG(syb9531; ju2187[P11S])*. The resulting strains, *dbd-2(e817); ju2195* and *dbd-2(syb9531; ju2187); ju2195,* were used to assess body length and vulval morphology.

The phenotypic effects of the *ju2195* suppressor on P11S phenotypes differed slightly depending on genetic background. We initially identified *sec-11(ju2195)* in the *e817* mutant (considered N2 background) strain and then outcrossed it separately to N2 and to CZ31333 *dbd-2(syb9531 ju2187)* [DBD-2(P11S)::mNG]. The resulting strains, CZ32094 *dbd-2(e817); ju2195* and CZ31415 *dbd-2(syb9531 ju2187); ju2195*, were used to assess body length and vulval morphology. Whereas *e817; ju2195* body length was normal (**Fig 6A**), *syb9531 ju2187; ju2195* animals were shorter than wild type and displayed vulval rupture, resembling the *dbd-2(lf)* phenotype. These observations suggest that DBD-2 mNG tagging may introduce a cryptic loss of function that is revealed in the suppressed *ju2195* background, potentially reflecting restored secretion of defective DBD-2 proteins.

### Imaging

Widefield and DIC images were acquired on a Zeiss Axio Imager M2 using PlanApo 40x/NA1.4 or 63x/NA1.4 objectives. To quantitate extraembryonic vesicles, we made single optical section DIC movies of threefold stage embryos using a 100x/NA1.4 objective and the locate/movie recorder function in Zen 3.1. Motile extraembryonic vesicles, defined as particles <2 µm diameter, were traced over 5-10 frames in movies of at least 3 embryos per genotype. Larger clumps of cellular debris were excluded.

For confocal imaging of cuticle markers, animals were immobilized using 10 mM levamisole in M9 buffer and mounted on 4% agar pads. Confocal z-stacks were acquired using a Zeiss LSM800 microscope. Laser power was adjusted according to the brightness of the individual cuticle marker. Z-stacks consisted of 11-15 optical sections with 0.3 µm step size, covering the full thickness of the adult cuticle. Panels in **Fig 3B** are either single slices or projections of two adjacent slices to fully capture marker localization. Embryo imaging used a Zeiss LSM900 confocal microscope equipped with Airyscan. For long-term imaging, early-stage embryos were isolated from plates under dissection microscopy and mounted for time-lapse acquisition. Imaging was performed in Resolution + Speed (SR-4Y) mode with three z-sections at 0.5 µm intervals. The mid-section plane was used for autofocus correction throughout imaging. Time-lapse acquisition was carried out for 2.5-4 h at 1 min intervals with the following settings: 3% laser power, 800 V gain, Z-correction on. Identical imaging conditions were applied to DBD-2::mNG(*ju2187*) [P11S] mutant embryos. For each condition, at least five embryos from independent animals were imaged and analyzed. Fluorescence intensity was quantitated in Fiji (ImageJ) in a 0.2 × 0.2 µm region of interest (ROI), from the same z-plane across timepoints.

For quantitative analysis of stress response reporters, P*nlp-29*-GFP(*frIs7*) (Pujol et al., 2008) and P*hsp-4*-GFP(*zcIs4*) (Calfon et al., 2002) were imaged in L4 stage animals at 10x magnification with consistent exposure times. ROIs were drawn around the entire animal and signal quantitated in Fiji. Background signal was subtracted and data normalized to the control mean.

FRAP experiments were performed using a Zeiss LSM 800 confocal microscope. Briefly, fluorescence was recorded from three regions of interest (ROIs): the bleached region, an unbleached reference region, and a background region. Following initial acquisition, the bleached ROI was photobleached, and fluorescence recovery was monitored every 30 s for 10 min. Percentage fluorescence recovery was calculated as described (Day et al., 2012).

### Permeability barrier assays

Hypotonicity survival and Hoechst 33342 uptake assays were performed as described (Pooranachithra et al., 2024). Assays for *dbd-2(P11S)* animals were conducted on L4 larvae, day 1, and day 2 adults (mid L4 + 24 or 48 h); due to the early adult lethality of *dbd-2(lf)* animals, assays were conducted only on mid L4 stage animals. Fluorescence was quantitated using Fiji in ROIs corresponding to the head regions shown in **Fig 2C** and normalized to wild type controls.

### Western blot analysis

To examine DBD-2 protein expression animals were harvested at three developmental stages: synchronized embryos (50 µL egg pellet; 2 biological replicates), L4 stage (0.5 mL worm pellet; 3 biological replicates), and mixed-stage populations (0.5-1 mL worm pellet; 3 biological replicates). Worm pellets were resuspended in lysis buffer (10 mM Tris-HCl pH 7.5, 150 mM NaCl, 0.5 mM EDTA, 0.5% Nonidet™ P40 Substitute, 1 mM PMSF, and protease inhibitor cocktail) and lysed on ice using a Qsonica LLC Misonix XL-2000 series sonicator (6 W power, 20 s ON / 20–40 s OFF cycles). Lysates were clarified by centrifugation at 8,500 rpm (≈9,691×g) for 20 minutes at 4 °C, and supernatants were collected. For immunoblots, samples were resolved on NuPAGE 4-12% Bis-Tris gradient gels (Thermo Fisher) and transferred to nitrocellulose membranes using the iBlot™ 3 Western Blot Transfer System (Thermo Fisher). Membranes were probed with an anti-mNeonGreen primary antibody (ChromoTek 32F6, 1:5,000) followed by a horseradish peroxidase (HRP)-conjugated secondary antibody (Thermo Fisher, 1: 100,000). Detection was performed using the SuperSignal™ West Femto Maximum Sensitivity Substrate (Thermo Fisher), and signals were captured using the Odyssey® Western Blot Imaging System (LI-COR Biosciences). Band intensities were quantified using Fiji (ImageJ), and mNG levels normalized to actin (anti-actin, Thermo Fisher, C4 clone).

### Sequence analysis

Multiple sequence alignments used EMBL-EBI Clustal Omega and were displayed using MView (Madeira et al., 2024). Genetic and physical map data are from WormBase WS296 (Sternberg et al., 2024).

### Quantitation and Statistical Analysis

Statistical analyses used GraphPad Prism 10. Data were tested for normality, and parametric or non-parametric tests used as appropriate. Statistical significance was determined using Fisher’s exact test, unpaired t test, or a Mann-Whitney test. For multiple comparisons we used one-way ANOVA or a Kruskal-Wallis test followed by the appropriate post test as noted in Figure legends.

## Acknowledgments

We thank Charlotte Sue, Hannah Nguyen, Karen Artiles, Yishi Jin, and members of the Chisholm and Fire labs for help and suggestions during this work. This research was supported by NIH R35GM134970 (ADC), R35GM163671 (ADC), and R35GM130366 (AZF). ADC is an Allen Distinguished Investigator. NJ was supported by a Stanford Graduate Fellowship.

## Declaration of Interests

The authors declare no competing interests.

## Author Contributions

*C. elegans* molecular genetics: PM, NJ. Imaging: PM. Analysis of permeability barrier function: KK. Characterization of *e817* genetics: JAH. Funding: AZF and ADC. Manuscript preparation: PM, NJ, JAH, AZF, ADC.

## Notes

### Competing Interest Statement

The authors have declared no competing interest.

## References

Akopian, D., Shen, K., Zhang, X., Shan, S.O., 2013. Signal recognition particle: an essential protein-targeting machine. Annu Rev Biochem 82, 693–721.

Armstrong, S.D., Babayan, S.A., Lhermitte-Vallarino, N., Gray, N., Xia, D., Martin, C., Kumar, S., Taylor, D.W., Blaxter, M.L., Wastling, J.M., Makepeace, B.L., 2014. Comparative analysis of the secretome from a model filarial nematode (*Litomosoides sigmodontis*) reveals maximal diversity in gravid female parasites. Mol Cell Proteomics 13, 2527–2544.

Arribere, J.A., Bell, R.T., Fu, B.X., Artiles, K.L., Hartman, P.S., Fire, A.Z., 2014. Efficient marker-free recovery of custom genetic modifications with CRISPR/Cas9 in *Caenorhabditis elegans*. Genetics 198, 837–846.

Birnbaum, S.K., Cohen, J.D., Belfi, A., Murray, J.I., Adams, J.R.G., Chisholm, A.D., Sundaram, M.V., 2023. The proprotein convertase BLI-4 promotes collagen secretion prior to assembly of the *Caenorhabditis elegan*s cuticle. PLoS Genet 19, e1010944.

Blobel, G., Dobberstein, B., 1975a. Transfer of proteins across membranes. I. Presence of proteolytically processed and unprocessed nascent immunoglobulin light chains on membrane-bound ribosomes of murine myeloma. J Cell Biol 67, 835–851.

Blobel, G., Dobberstein, B., 1975b. Transfer of proteins across membranes. II. Reconstitution of functional rough microsomes from heterologous components. J Cell Biol 67, 852–862.

Brenner, S., 1974. The genetics of *Caenorhabditis elegans*. Genetics 77, 71–94.

Calfon, M., Zeng, H., Urano, F., Till, J.H., Hubbard, S.R., Harding, H.P., Clark, S.G., Ron, D., 2002. IRE1 couples endoplasmic reticulum load to secretory capacity by processing the XBP-1 mRNA. Nature 415, 92–96.

Cao, W.X., Merritt, D.M., Pe, K., Cesar, M., Hobert, O., 2024. Comparative analysis of new mScarlet-based red fluorescent tags in *Caenorhabditis elegans*. Genetics 228.

Chang, T.H., Hsieh, F.L., Smallwood, P.M., Gabelli, S.B., Nathans, J., 2020. Structure of the RECK CC domain, an evolutionary anomaly. Proc Natl Acad Sci U S A 117, 15104–15111.

Chen, L., Krause, M., Draper, B., Weintraub, H., Fire, A., 1992. Body-wall muscle formation in *Caenorhabditis elegans* embryos that lack the MyoD homolog *hlh-1*. Science 256, 240–243.

Chung, Y., Borbuliak, M., Hwang, S., Souza, P.C.T., Kim, H., 2026. The Sec11 C-terminal short helix promotes productive engagement of internal signal sequences with the signal peptidase complex. J Biol Chem 302, 113442.

Cuesta-Astroz, Y., Oliveira, F.S., Nahum, L.A., Oliveira, G., 2017. Helminth secretomes reflect different lifestyles and parasitized hosts. Int J Parasitol 47, 529–544.

Day, C.A., Kraft, L.J., Kang, M., Kenworthy, A.K., 2012. Analysis of protein and lipid dynamics using confocal fluorescence recovery after photobleaching (FRAP). Curr Protoc Cytom Chapter 2, Unit2 19.

Evans, E.A., Gilmore, R., Blobel, G., 1986. Purification of microsomal signal peptidase as a complex. Proc Natl Acad Sci U S A 83, 581–585.

Fares, H., Greenwald, I., 2001. Genetic analysis of endocytosis in *Caenorhabditis elegans*: coelomocyte uptake defective mutants. Genetics 159, 133–145.

Gahoi, S., Singh, S., Gautam, B., 2019. Genome-wide identification and comprehensive analysis of Excretory/Secretory proteins in nematodes provide potential drug targets for parasite control. Genomics 111, 297–309.

Guo, H., Xiong, Y., Witkowski, P., Cui, J., Wang, L.J., Sun, J., Lara-Lemus, R., Haataja, L., Hutchison, K., Shan, S.O., Arvan, P., Liu, M., 2014. Inefficient translocation of preproinsulin contributes to pancreatic beta cell failure and late-onset diabetes. J Biol Chem 289, 16290–16302.

Gutierrez Guarnizo, S.A., Kellogg, M.K., Miller, S.C., Tikhonova, E.B., Karamysheva, Z.N., Karamyshev, A.L., 2023. Pathogenic signal peptide variants in the human genome. NAR Genom Bioinform 5, lqad093.

Hamaoka, B.Y., Dann, C.E., 3rd, Geisbrecht, B.V., Leahy, D.J., 2004. Crystal structure of Caenorhabditis elegans HER-1 and characterization of the interaction between HER-1 and TRA-2A. Proc Natl Acad Sci U S A 101, 11673–11678.

Hegde, R.S., Bernstein, H.D., 2006. The surprising complexity of signal sequences. Trends Biochem Sci 31, 563–571.

Hegde, R.S., Zavodszky, E., 2019. Recognition and Degradation of Mislocalized Proteins in Health and Disease. Cold Spring Harb Perspect Biol 11.

Hodgkin, J., 1983. Male Phenotypes and Mating Efficiency in *CAENORHABDITIS ELEGANS*. Genetics 103, 43–64.

Hodgkin, J., Barnes, T.M., 1991. More is not better: brood size and population growth in a self-fertilizing nematode. Proc Biol Sci 246, 19–24.

Itskanov, S., Park, E., 2023. Mechanism of Protein Translocation by the Sec61 Translocon Complex. Cold Spring Harb Perspect Biol 15.

Juszkiewicz, S., Hegde, R.S., 2018. Quality Control of Orphaned Proteins. Mol Cell 71, 443–457.

Kanzaki, N., Tsai, I.J., Tanaka, R., Hunt, V.L., Liu, D., Tsuyama, K., Maeda, Y., Namai, S., Kumagai, R., Tracey, A., Holroyd, N., Doyle, S.R., Woodruff, G.C., Murase, K., Kitazume, H., Chai, C., Akagi, A., Panda, O., Ke, H.M., Schroeder, F.C., Wang, J., Berriman, M., Sternberg, P.W., Sugimoto, A., Kikuchi, T., 2018. Biology and genome of a newly discovered sibling species of *Caenorhabditis elegans*. Nat Commun 9, 3216.

Karamyshev, A.L., Patrick, A.E., Karamysheva, Z.N., Griesemer, D.S., Hudson, H., Tjon-Kon-Sang, S., Nilsson, I., Otto, H., Liu, Q., Rospert, S., von Heijne, G., Johnson, A.E., Thomas, P.J., 2014. Inefficient SRP interaction with a nascent chain triggers a mRNA quality control pathway. Cell 156, 146–157.

Karaplis, A.C., Lim, S.K., Baba, H., Arnold, A., Kronenberg, H.M., 1995. Inefficient membrane targeting, translocation, and proteolytic processing by signal peptidase of a mutant preproparathyroid hormone protein. J Biol Chem 270, 1629–1635.

Keeley, D.P., Hastie, E., Jayadev, R., Kelley, L.C., Chi, Q., Payne, S.G., Jeger, J.L., Hoffman, B.D., Sherwood, D.R., 2020. Comprehensive Endogenous Tagging of Basement Membrane Components Reveals Dynamic Movement within the Matrix Scaffolding. Dev Cell 54, 60–74 e67.

Kuwabara, P.E., Okkema, P.G., Kimble, J., 1992. *tra-2* encodes a membrane protein and may mediate cell communication in the *Caenorhabditis elegans* sex determination pathway. Mol Biol Cell 3, 461–473.

Li, J., Han, S., Li, H., Udeshi, N.D., Svinkina, T., Mani, D.R., Xu, C., Guajardo, R., Xie, Q., Li, T., Luginbuhl, D.J., Wu, B., McLaughlin, C.N., Xie, A., Kaewsapsak, P., Quake, S.R., Carr, S.A., Ting, A.Y., Luo, L., 2020. Cell-Surface Proteomic Profiling in the Fly Brain Uncovers Wiring Regulators. Cell 180, 373–386 e315.

Liaci, A.M., Forster, F., 2021. Take Me Home, Protein Roads: Structural Insights into Signal Peptide Interactions during ER Translocation. Int J Mol Sci 22.

Liaci, A.M., Steigenberger, B., Telles de Souza, P.C., Tamara, S., Grollers-Mulderij, M., Ogrissek, P., Marrink, S.J., Scheltema, R.A., Forster, F., 2021. Structure of the human signal peptidase complex reveals the determinants for signal peptide cleavage. Mol Cell 81, 3934–3948 e3911.

Loer, C.M., Calvo, A.C., Watschinger, K., Werner-Felmayer, G., O’Rourke, D., Stroud, D., Tong, A., Gotenstein, J.R., Chisholm, A.D., Hodgkin, J., Werner, E.R., Martinez, A., 2015. Cuticle integrity and biogenic amine synthesis in *Caenorhabditis elegans* require the cofactor tetrahydrobiopterin (BH4). Genetics 200, 237–253.

Macharia, T.N., Duong, T.A., Moleleki, L.N., 2023. In silico secretome analyses of the polyphagous root-knot nematode *Meloidogyne javanica*: a resource for studying M. javanica secreted proteins. BMC Genomics 24, 296.

Madeira, F., Madhusoodanan, N., Lee, J., Eusebi, A., Niewielska, A., Tivey, A.R.N., Lopez, R., Butcher, S., 2024. The EMBL-EBI Job Dispatcher sequence analysis tools framework in 2024. Nucleic Acids Res 52, W521–W525.

Manuel Liaci, A., Vismpas, D., Kjolbye, L.R., Skalidis, I., Pereira, G.P., Koh, A.F., Grollers-Mulderij, M., Kotecha, A., Souza, P.C.T., Forster, F., 2026. Structural basis of signal peptide recognition by the signal peptidase complex. Nat Commun 17.

McMahon, L., Muriel, J.M., Roberts, B., Quinn, M., Johnstone, I.L., 2003. Two sets of interacting collagens form functionally distinct substructures within a *Caenorhabditis elegans* extracellular matrix. Mol Biol Cell 14, 1366–1378.

Meeuse, M.W.M., Hauser, Y.P., Nahar, S., Smith, A.A.T., Braun, K., Azzi, C., Rempfler, M., Grosshans, H., 2023. *C. elegans* molting requires rhythmic accumulation of the Grainyhead/LSF transcription factor GRH-1. EMBO J 42, e111895.

Mok, D.Z., Sternberg, P.W., Inoue, T., 2015. Morphologically defined sub-stages of *C. elegans* vulval development in the fourth larval stage. BMC Dev Biol 15, 26.

Nika, L., Gibson, T., Konkus, R., Karp, X., 2016. Fluorescent Beads Are a Versatile Tool for Staging *Caenorhabditis elegans* in Different Life Histories. G3 (Bethesda) 6, 1923–1933.

Nishiwaki, K., Miwa, J., 1998. Mutations in genes encoding extracellular matrix proteins suppress the *emb-5* gastrulation defect in *Caenorhabditis elegans*. Mol Gen Genet 259, 2–12.

Njume, F.N., Razzauti, A., Soler, M., Perschin, V., Fazeli, G., Bourez, A., Delporte, C., Ghogomu, S.M., Poelvoorde, P., Pichard, S., Birck, C., Poterszman, A., Souopgui, J., Van Antwerpen, P., Stigloher, C., Vanhamme, L., Laurent, P., 2022. A lipid transfer protein ensures nematode cuticular impermeability. iScience 25, 105357.

Oh, J., Takahashi, R., Kondo, S., Mizoguchi, A., Adachi, E., Sasahara, R.M., Nishimura, S., Imamura, Y., Kitayama, H., Alexander, D.B., Ide, C., Horan, T.P., Arakawa, T., Yoshida, H., Nishikawa, S., Itoh, Y., Seiki, M., Itohara, S., Takahashi, C., Noda, M., 2001. The membrane-anchored MMP inhibitor RECK is a key regulator of extracellular matrix integrity and angiogenesis. Cell 107, 789–800.

Okakpu, O.K., Dillman, A.R., 2022. Review of the Role of Parasitic Nematode Excretory/Secretory Proteins in Host Immunomodulation. J Parasitol 108, 199–208.

Park, S., Noblett, N., Pitts, L., Colavita, A., Wehman, A.M., Jin, Y., Chisholm, A.D., 2024. Dopey-dependent regulation of extracellular vesicles maintains neuronal morphology. Curr Biol 34, 4920–4933 e4911.

Pei, J., Andreeva, A., Chuguransky, S., Lazaro Pinto, B., Paysan-Lafosse, T., Dustin Schaeffer, R., Bateman, A., Cong, Q., Grishin, N.V., 2024. Bridging the Gap between Sequence and Structure Classifications of Proteins with AlphaFold Models. J Mol Biol 436, 168764.

Perry, M.D., Trent, C., Robertson, B., Chamblin, C., Wood, W.B., 1994. Sequenced alleles of the *Caenorhabditis elegans* sex-determining gene *her-1* include a novel class of conditional promoter mutations. Genetics 138, 317–327.

Pooranachithra, M., Jyo, E.M., Brouilly, N., Pujol, N., Ernst, A.M., Chisholm, A.D., 2024. *C. elegans* epicuticlins define specific compartments in the apical extracellular matrix and function in wound repair. Development 151.

Pujol, N., Cypowyj, S., Ziegler, K., Millet, A., Astrain, A., Goncharov, A., Jin, Y., Chisholm, A.D., Ewbank, J.J., 2008. Distinct innate immune responses to infection and wounding in the *C. elegans* epidermis. Curr Biol 18, 481–489.

Qi, X., Hu, Q., Elghobashi-Meinhardt, N., Long, T., Chen, H., Li, X., 2023. Molecular basis of Wnt biogenesis, secretion, and Wnt7-specific signaling. Cell 186, 5028–5040 e5014.

Ragle, J.M., Pooranachithra, M., Ashley, G.E., Cadena, E., Blank, B., Kang, K., Chen, C., Bhowmick, A.R., Mercado, S.H., Wells, T.E., Clancy, J.C., Chisholm, A.D., Ward, J.D., 2026. A systematic fluorescently tagged protein toolkit for dissecting apical extracellular matrix patterning in *C. elegans*. PLOS Biol.

Rolls, M.M., Hall, D.H., Victor, M., Stelzer, E.H., Rapoport, T.A., 2002. Targeting of rough endoplasmic reticulum membrane proteins and ribosomes in invertebrate neurons. Mol Biol Cell 13, 1778–1791.

Sandhu, A., Badal, D., Sheokand, R., Tyagi, S., Singh, V., 2021. Specific collagens maintain the cuticle permeability barrier in *Caenorhabditis elegans*. Genetics 217.

Shin, H., Lee, H., Fejes, A.P., Baillie, D.L., Koo, H.S., Jones, S.J., 2011. Gene expression profiling of oxidative stress response of *C. elegans* aging defective AMPK mutants using massively parallel transcriptome sequencing. BMC Res Notes 4, 34.

Simizu, S., Takagi, S., Tamura, Y., Osada, H., 2005. RECK-mediated suppression of tumor cell invasion is regulated by glycosylation in human tumor cell lines. Cancer Res 65, 7455–7461.

Sternberg, P.W., Van Auken, K., Wang, Q., Wright, A., Yook, K., Zarowiecki, M., Arnaboldi, V., Becerra, A., Brown, S., Cain, S., Chan, J., Chen, W.J., Cho, J., Davis, P., Diamantakis, S., Dyer, S., Grigoriadis, D., Grove, C.A., Harris, T., Howe, K., Kishore, R., Lee, R., Longden, I., Luypaert, M., Muller, H.M., Nuin, P., Quinton-Tulloch, M., Raciti, D., Schedl, T., Schindelman, G., Stein, L., 2024. WormBase 2024: status and transitioning to Alliance infrastructure. Genetics 227.

Streit, A., Li, W., Robertson, B., Schein, J., Kamal, I.H., Marra, M., Wood, W.B., 1999. Homologs of the *Caenorhabditis elegans* masculinizing gene *her-1* in *C. briggsae* and the filarial parasite *Brugia malayi*. Genetics 152, 1573–1584.

Sundaram, M.V., Pujol, N., 2024. The *Caenorhabditis elegans* cuticle and precuticle: a model for studying dynamic apical extracellular matrices in vivo. Genetics 227.

Symoens, S., Malfait, F., Renard, M., Andre, J., Hausser, I., Loeys, B., Coucke, P., De Paepe, A., 2009. COL5A1 signal peptide mutations interfere with protein secretion and cause classic Ehlers-Danlos syndrome. Hum Mutat 30, E395–403.

Taylor, S.R., Santpere, G., Weinreb, A., Barrett, A., Reilly, M.B., Xu, C., Varol, E., Oikonomou, P., Glenwinkel, L., McWhirter, R., Poff, A., Basavaraju, M., Rafi, I., Yemini, E., Cook, S.J., Abrams, A., Vidal, B., Cros, C., Tavazoie, S., Sestan, N., Hammarlund, M., Hobert, O., Miller, D.M., 3rd, 2021. Molecular topography of an entire nervous system. Cell 184, 4329–4347 e4323.

Thein, M.C., McCormack, G., Winter, A.D., Johnstone, I.L., Shoemaker, C.B., Page, A.P., 2003. *Caenorhabditis elegans* exoskeleton collagen COL-19: an adult-specific marker for collagen modification and assembly, and the analysis of organismal morphology. Dev Dyn 226, 523–539.

Tong, A., Lynn, G., Ngo, V., Wong, D., Moseley, S.L., Ewbank, J.J., Goncharov, A., Wu, Y.C., Pujol, N., Chisholm, A.D., 2009. Negative regulation of *Caenorhabditis elegans* epidermal damage responses by death-associated protein kinase. Proc Natl Acad Sci U S A 106, 1457–1461.

Tong, Y., Becker, M., Schierloh, U., Natividade da Silva, F., Haataja, L., Cai, Y., Patel, K.A., Kobaisi, F., Mirshahi, U.L., Colclough, K., Javed, M.S., Wakeling, M.N., Fantuzzi, F., Lytrivi, M., Sawatani, T., Arroyo, M.N., Yi, X., Vinci, C., Montaser, H., Pachera, N., Otonkoski, T., Igoillo-Esteve, M., Scharfmann, R., Hattersley, A.T., Arvan, P., De Beaufort, C., Cnop, M., 2026. A new form of diabetes caused by INS mutations defined by zygosity, stem cell and population data. EMBO Mol Med 18, 620–645.

Tzelos, T., Matthews, J.B., Buck, A.H., Simbari, F., Frew, D., Inglis, N.F., McLean, K., Nisbet, A.J., Whitelaw, C.B., Knox, D.P., McNeilly, T.N., 2016. A preliminary proteomic characterisation of extracellular vesicles released by the ovine parasitic nematode, *Teladorsagia circumcincta*. Vet Parasitol 221, 84–92.

Uhlen, M., Karlsson, M.J., Hober, A., Svensson, A.S., Scheffel, J., Kotol, D., Zhong, W., Tebani, A., Strandberg, L., Edfors, F., Sjostedt, E., Mulder, J., Mardinoglu, A., Berling, A., Ekblad, S., Dannemeyer, M., Kanje, S., Rockberg, J., Lundqvist, M., Malm, M., Volk, A.L., Nilsson, P., Manberg, A., Dodig-Crnkovic, T., Pin, E., Zwahlen, M., Oksvold, P., von Feilitzen, K., Haussler, R.S., Hong, M.G., Lindskog, C., Ponten, F., Katona, B., Vuu, J., Lindstrom, E., Nielsen, J., Robinson, J., Ayoglu, B., Mahdessian, D., Sullivan, D., Thul, P., Danielsson, F., Stadler, C., Lundberg, E., Bergstrom, G., Gummesson, A., Voldborg, B.G., Tegel, H., Hober, S., Forsstrom, B., Schwenk, J.M., Fagerberg, L., Sivertsson, A., 2019. The human secretome. Sci Signal 12.

Urano, F., Calfon, M., Yoneda, T., Yun, C., Kiraly, M., Clark, S.G., Ron, D., 2002. A survival pathway for *Caenorhabditis elegans* with a blocked unfolded protein response. J Cell Biol 158, 639–646.

Vallon, M., Yuki, K., Nguyen, T.D., Chang, J., Yuan, J., Siepe, D., Miao, Y., Essler, M., Noda, M., Garcia, K.C., Kuo, C.J., 2018. A RECK-WNT7 Receptor-Ligand Interaction Enables Isoform-Specific Regulation of Wnt Bioavailability. Cell Rep 25, 339–349 e339.

von Heijne, G., 1985. Signal sequences. The limits of variation. J Mol Biol 184, 99–105.

Wang, S.K., Zhang, H., Lin, H.C., Wang, Y.L., Lin, S.C., Seymen, F., Koruyucu, M., Simmer, J.P., Hu, J.C., 2024. AMELX Mutations and Genotype-Phenotype Correlation in X-Linked Amelogenesis Imperfecta. Int J Mol Sci 25.

Wang, T., Van Steendam, K., Dhaenens, M., Vlaminck, J., Deforce, D., Jex, A.R., Gasser, R.B., Geldhof, P., 2013. Proteomic analysis of the excretory-secretory products from larval stages of *Ascaris suum* reveals high abundance of glycosyl hydrolases. PLoS Negl Trop Dis 7, e2467.

Wang, W., Perens, E.A., Oikonomou, G., Wallace, S.W., Lu, Y., Shaham, S., 2017. IGDB-2, an Ig/FNIII protein, binds the ion channel LGC-34 and controls sensory compartment morphogenesis in *C. elegans*. Dev Biol 430, 105–112.

Yoshimura, J., Ichikawa, K., Shoura, M.J., Artiles, K.L., Gabdank, I., Wahba, L., Smith, C.L., Edgley, M.L., Rougvie, A.E., Fire, A.Z., Morishita, S., Schwarz, E.M., 2019. Recompleting the *Caenorhabditis elegans* genome. Genome Res 29, 1009–1022.

Yu, H., Larsen, P.L., 2001. DAF-16-dependent and independent expression targets of DAF-2 insulin receptor-like pathway in *Caenorhabditis elegans* include FKBPs. J Mol Biol 314, 1017–1028.

Yu, X., Lu, N., Zhou, Z., 2008. Phagocytic receptor CED-1 initiates a signaling pathway for degrading engulfed apoptotic cells. PLoS Biol 6, e61.

Zivna, M., Kidd, K., Zaidan, M., Vyletal, P., Baresova, V., Hodanova, K., Sovova, J., Hartmannova, H., Votruba, M., Treslova, H., Jedlickova, I., Sikora, J., Hulkova, H., Robins, V., Hnizda, A., Zivny, J., Papagregoriou, G., Mesnard, L., Beck, B.B., Wenzel, A., Tory, K., Haeffner, K., Wolf, M.T.F., Bleyer, M.E., Sayer, J.A., Ong, A.C.M., Balogh, L., Jakubowska, A., Laszkiewicz, A., Clissold, R., Shaw-Smith, C., Munshi, R., Haws, R.M., Izzi, C., Capelli, I., Santostefano, M., Graziano, C., Scolari, F., Sussman, A., Trachtman, H., Decramer, S., Matignon, M., Grimbert, P., Shoemaker, L.R., Stavrou, C., Abdelwahed, M., Belghith, N., Sinclair, M., Claes, K., Kopel, T., Moe, S., Deltas, C., Knebelmann, B., Rampoldi, L., Kmoch, S., Bleyer, A.J., 2020. An international cohort study of autosomal dominant tubulointerstitial kidney disease due to REN mutations identifies distinct clinical subtypes. Kidney Int 98, 1589–1604.

