## Supplementary figures and images for "Pathogenic signal peptide variants in the barrier protein DBD-2 affect apical ECM secretion and are suppressed by altered signal peptidase function"

### Supplementary Figures 1-6

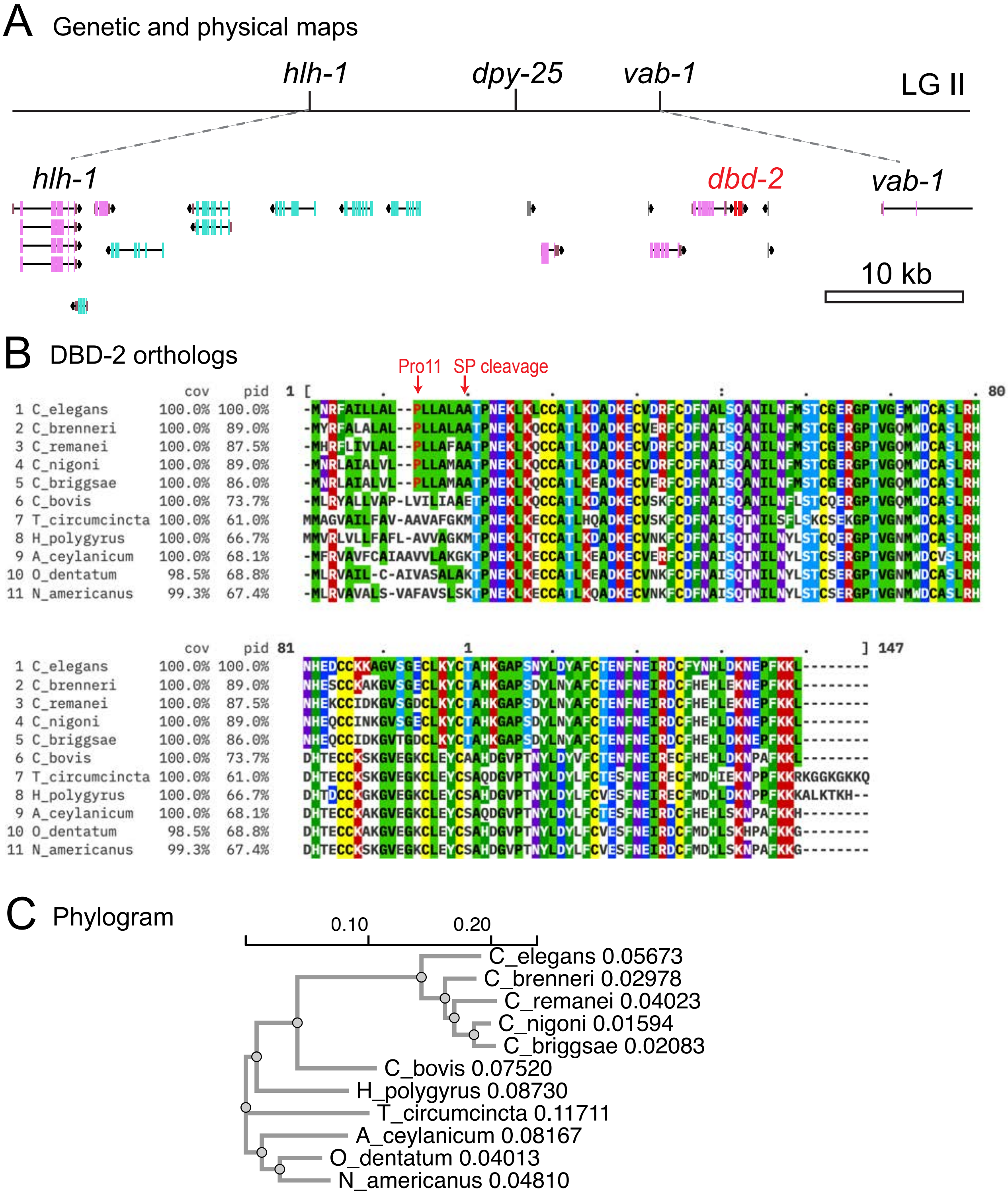

A Genetic and physical maps
hlh-1
dpy-25
vab-1
LG II
hlh-1
dbd-2
vab-1
10 kb
B DBD-2 orthologs
Pro11
SP cleavage
cov pid 1 [ . . . . : . . . 80
1 C_elegans 100.0% 100.0% -MNRFAILLAL--PLLALAATPNEKLKLCCATLKDADKECVDRFCDFNALSQANILNFMSTCGERGPTVGEMWDCASLRH
2 C_brenneri 100.0% 89.0% -MYRFALALAL--PLLALAATPNEKLKQCCATLKDADKECVERFCDFNAISQANILNFMSTCGERGPTVGQMWDCASLRH
3 C_remanei 100.0% 87.5% -MHRFLIVLAL--PLLAFAATPNEKLKQCCATLKDADKECVDRFCDFNAISQANILNFMSTCGERGPTVGQMWDCASLRH
4 C_nigoni 100.0% 89.0% -MNRLAIALVL--PLLAMAATPNEKLKQCCATLKDADKECVDRFCDFNAISQANILNFMSTCGERGPTVGQMWDCASLRH
5 C_briggsae 100.0% 86.0% -MNRLAIALVL--PLLAMAATPNEKLKQCCATLKEADKECVERFCDFNAISQANILNFMSTCGERGPTVGQMWDCASLRH
6 C_bovis 100.0% 73.7% -MLRYALLVAP-LVILIAAETPNEKLKQCCATLKDADKECVSKFCDFNAISQANILNFLSTCQERGPTVGQMWDCASLRH
7 T_circumcincta 100.0% 61.0% MMAGVAILFAV-AAVAFGKMTPNEKLKECCATLHQADKECVSKFCDFNAISQTNILSFLSKCSEKGPTVGNMWDCASLRH
8 H_polygyrus 100.0% 66.7% MMVRLVLLFAFL-AVVAGKMTPNEKLKTCCATLKDADKECVNKFCDFNAISQTNILNYLSTCQERGPTVGNMWDCASLRH
9 A_ceylanicum 100.0% 68.1% -MFRVAVFCAIAAVVLAKGKTPNEKLKECCATLKEADKECVERFCDFNAISQTNILNYLSTCSERGPTVGNMWDCVSLRH
10 O_dentatum 98.5% 68.8% -MLRVAIL-C-AIVASALAKTPNEKLKECCATLKEADKECVNKFCDFNAISQTNILNYLSTCSERGPTVGNMWDCASLRH
11 N_americanus 99.3% 67.4% -MLRVAVALS-VAFAVSLSKTPNEKLKECCATLKQADKECVNKFCDFNAISQTNILNYLSTCSERGPTVGNMWDCASLRH
cov pid 81 . 1 . . . . ] 147
1 C_elegans 100.0% 100.0% NHEDCCKKAGVSGECLKYCTAHKGAPSNYLDYAFCTENFNEIRDCFYNHLDKNEPFKKL--------
2 C_brenneri 100.0% 89.0% NHESCCKAKGVSGECLKYCTAHKGAPSDYLNYAFCTENFNEIRDCFHEHLEKNEPFKKL--------
3 C_remanei 100.0% 87.5% NHEKCCIDKGVSGDCLKYCTAHKGAPSDYLNYAFCTENFNEIRDCFHEHLEKNEPFKKL--------
4 C_nigoni 100.0% 89.0% NHEQCCINKGVSGECLKYCTAHKGAPSDYLNYAFCTENFNEIRDCFHEHLDKNEPFKKL--------
5 C_briggsae 100.0% 86.0% NHEQCCIDKGVTGDCLKYCTAHKGAPSDYLNYAFCTENFNEIRDCFHEHLDKNEPFKKL--------
6 C_bovis 100.0% 73.7% DHTECCKSKGVEGKCLEYCAAHDGVPTNYLDYVFCTENFNEIRECFHEHLDKNPAFKKL--------
7 T_circumcincta 100.0% 61.0% DHTECCKSKGVEGKCLEYCSAQDGVPTNYLDYLFCTESFNEIRECFMDHIEKNPPFKKRKGGKGKKQ
8 H_polygyrus 100.0% 66.7% DHTDCCKGKGVEGKCLEYCSAHDGVPTNYLDYLFCVESFNEIRECFMDHLDKNPPFKKKALKTKH--
9 A_ceylanicum 100.0% 68.1% DHTECCKAKGVEGKCLEYCSAQDGVPTNYLDYLFCTESFNEIRDCFHEHLSKNPAFKKH--------
10 O_dentatum 98.5% 68.8% DHTECCKAKGVEGKCLEYCSAHDGVPTNYLDYLFCVESFNEIRDCFMDHLSKHPAFKKG--------
11 N_americanus 99.3% 67.4% DHTECCKSKGVEGKCLEYCSAHDGVPTNYLDYLFCVESFNEIRDCFMDHLSKNPAFKKG--------
C Phylogram
0.10
0.20
C_elegans 0.05673
C_brenneri 0.02978
C_remanei 0.04023
C_nigoni 0.01594
C_briggsae 0.02083
C_bovis 0.07520
H_polygyrus 0.08730
T_circumcincta 0.11711
A_ceylanicum 0.08167
O_dentatum 0.04013
N_americanus 0.04810


Figure S1

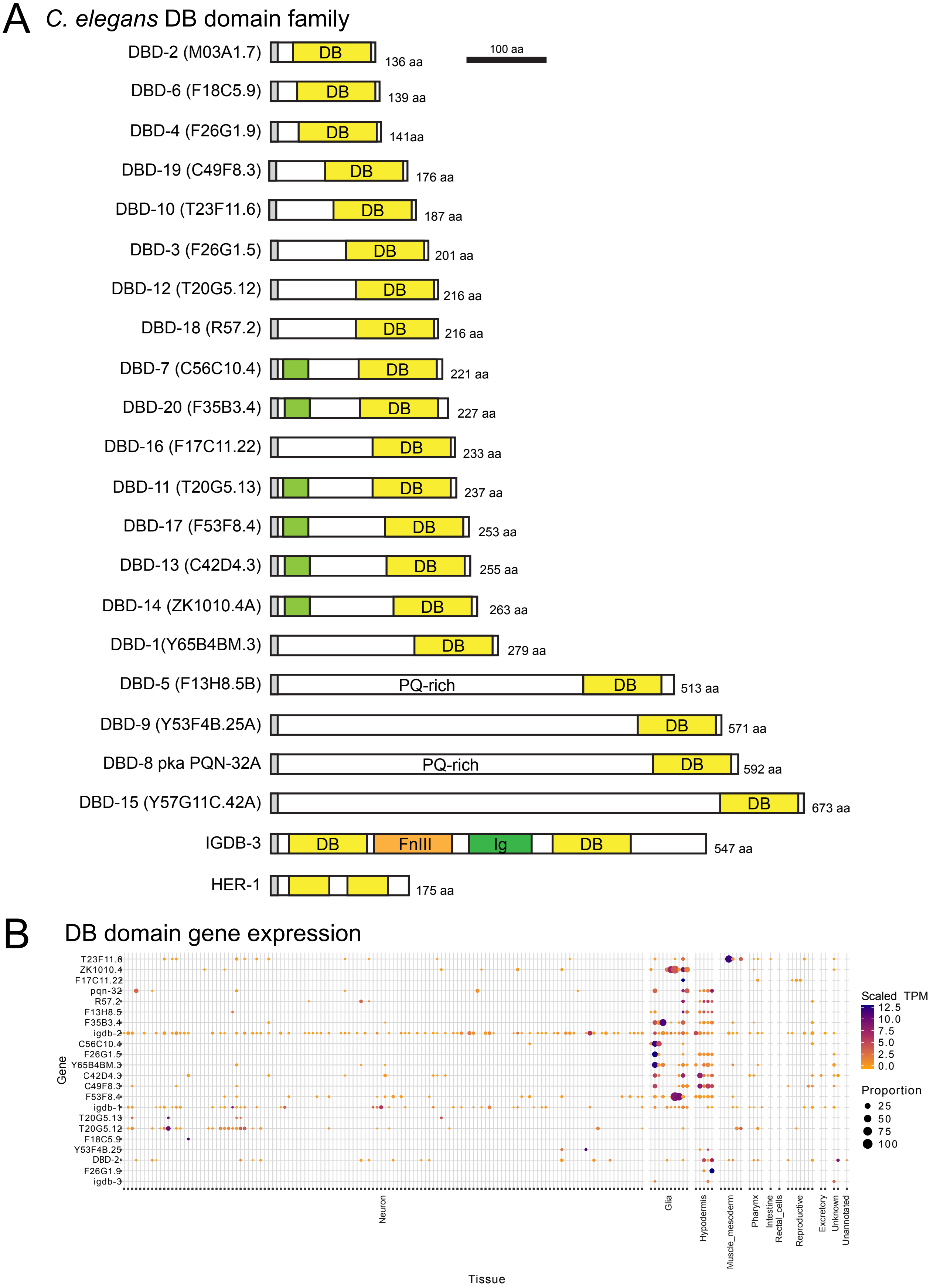

A
C. elegans DB domain family
100 aa
DBD-2 (M03A1.7) DB 136 aa
DBD-6 (F18C5.9) DB 139 aa
DBD-4 (F26G1.9) DB 141aa
DBD-19 (C49F8.3) DB 176 aa
DBD-10 (T23F11.6) DB 187 aa
DBD-3 (F26G1.5) DB 201 aa
DBD-12 (T20G5.12) DB 216 aa
DBD-18 (R57.2) DB 216 aa
DBD-7 (C56C10.4) DB 221 aa
DBD-20 (F35B3.4) DB 227 aa
DBD-16 (F17C11.22) DB 233 aa
DBD-11 (T20G5.13) DB 237 aa
DBD-17 (F53F8.4) DB 253 aa
DBD-13 (C42D4.3) DB 255 aa
DBD-14 (ZK1010.4A) DB 263 aa
DBD-1(Y65B4BM.3) DB 279 aa
DBD-5 (F13H8.5B) PQ-rich DB 513 aa
DBD-9 (Y53F4B.25A) DB 571 aa
DBD-8 pka PQN-32A PQ-rich DB 592 aa
DBD-15 (Y57G11C.42A) DB 673 aa
IGDB-3 DB FnIII Ig DB 547 aa
HER-1 175 aa
B
DB domain gene expression
Gene
T23F11.6
ZK1010.4
F17C11.22
pqn-32
R57.2
F13H8.5
F35B3.4
igdb-2
C56C10.4
F26G1.5
Y65B4BM.3
C42D4.3
C49F8.3
F53F8.4
igdb-1
T20G5.13
T20G5.12
F18C5.9
Y53F4B.25
DBD-2
F26G1.9
igdb-3
Neuron
Glia
Hypodermis
Muscle_mesoderm
Pharynx
Intestine
Rectal_cells
Reproductive
Excretory
Unknown
Unannotated
Tissue
Scaled TPM
12.5
10.0
7.5
5.0
2.5
0.0
Proportion
25
50
75
100


Figure S2

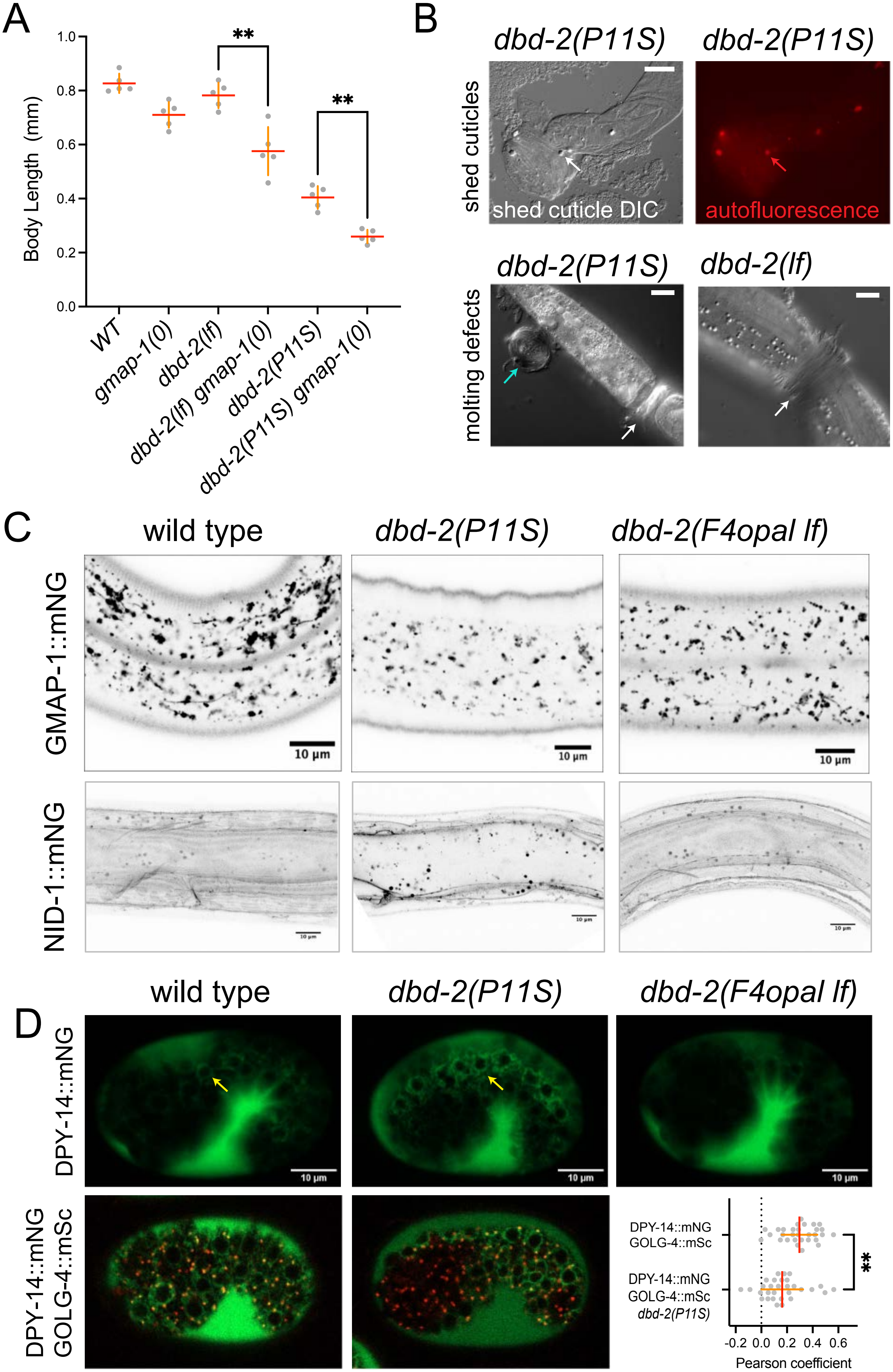


A
Body Length (mm)
1.0
0.8
0.6
0.4
0.2
0.0
**
**
WT
gmap-1(0)
dbd-2(lf)
dbd-2(lf) gmap-1(0)
dbd-2(P11S)
dbd-2(P11S) gmap-1(0)
B
shed cuticles
dbd-2(P11S)
shed cuticle DIC
dbd-2(P11S)
autofluorescence
molting defects
dbd-2(P11S)
dbd-2(lf)
C
wild type
dbd-2(P11S)
dbd-2(F4opal lf)
GMAP-1::mNG
10 µm
10 µm
10 µm
NID-1::mNG
10 µm
10 µm
10 µm
D
wild type
dbd-2(P11S)
dbd-2(F4opal lf)
DPY-14::mNG
10 µm
10 µm
10 µm
DPY-14::mNG GOLG-4::mSc
DPY-14::mNG GOLG-4::mSc
DPY-14::mNG GOLG-4::mSc dbd-2(P11S)
**
-0.2 0.0 0.2 0.4 0.6
Pearson coefficient


Figure S3

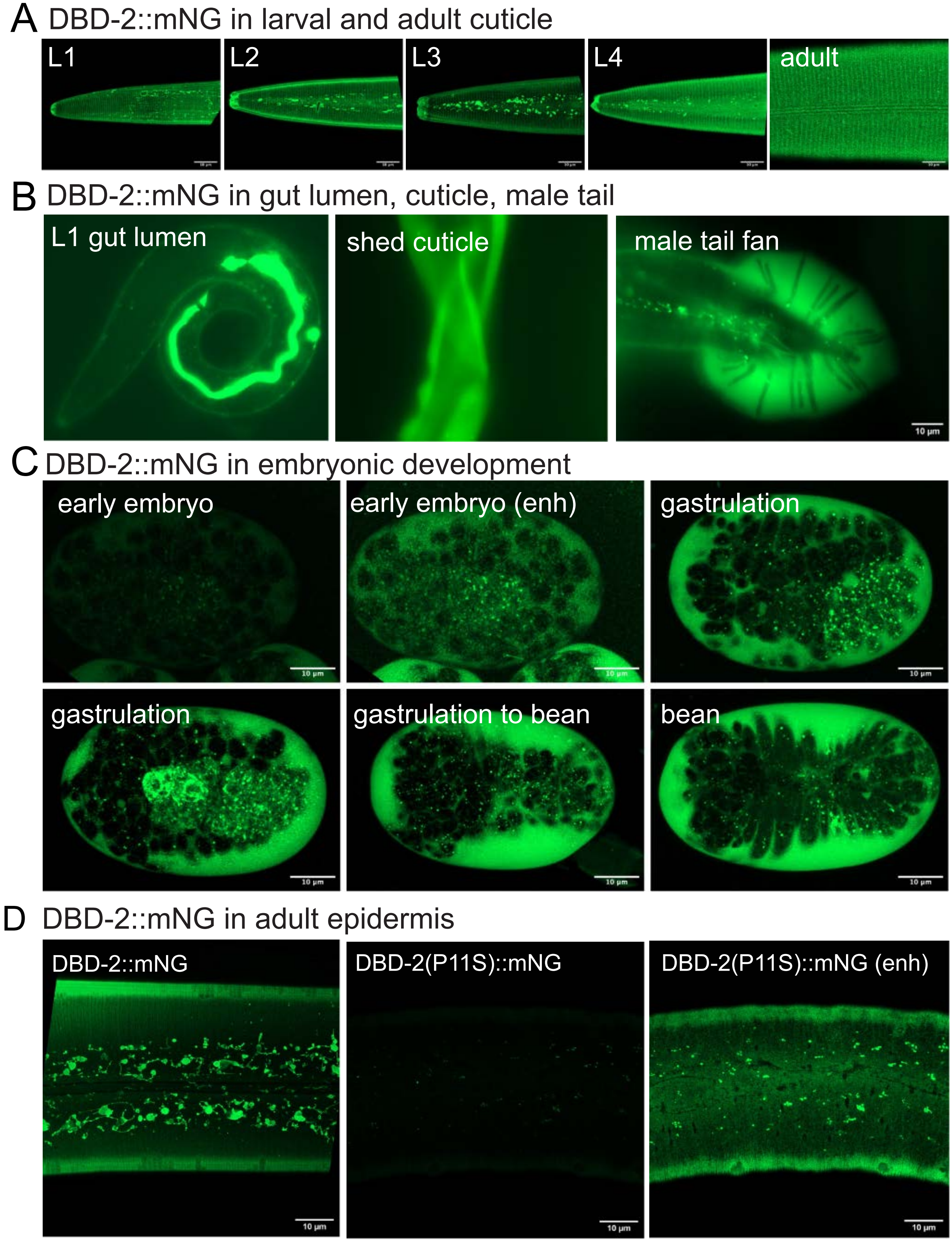

A DBD-2::mNG in larval and adult cuticle
L1
L2
L3
L4
adult
10 µm
10 µm
10 µm
10 µm
10 µm
B DBD-2::mNG in gut lumen, cuticle, male tail
L1 gut lumen
shed cuticle
male tail fan
10 µm
C DBD-2::mNG in embryonic development
early embryo
10 µm
early embryo (enh)
10 µm
gastrulation
10 µm
gastrulation
10 µm
gastrulation to bean
10 µm
bean
10 µm
D DBD-2::mNG in adult epidermis
DBD-2::mNG
10 µm
DBD-2(P11S)::mNG
10 µm
DBD-2(P11S)::mNG (enh)
10 µm


Figure S4

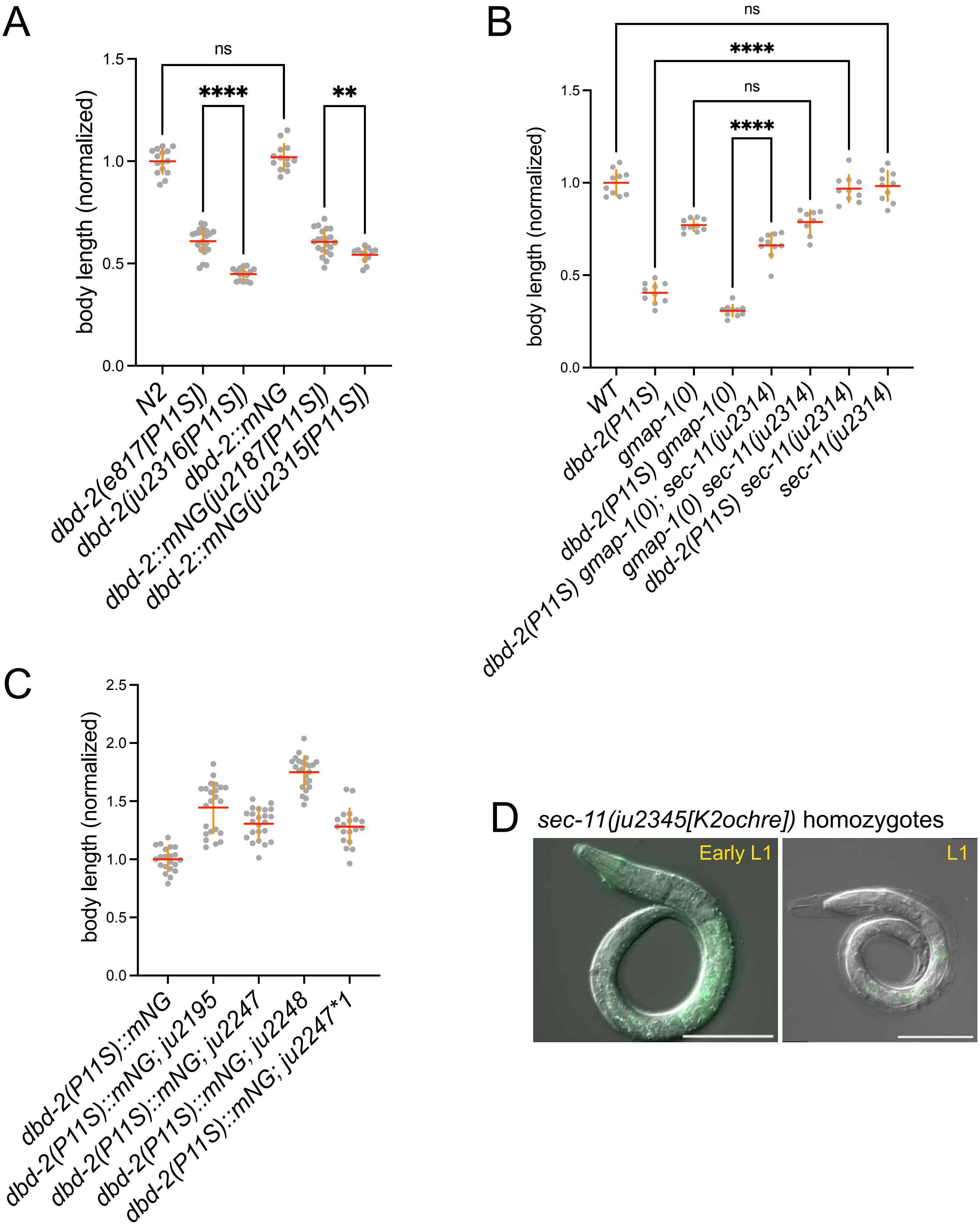

A
body length (normalized)
1.5
1.0
0.5
0.0
ns
****
**
N2
dbd-2(e817[P11S])
dbd-2(ju2316[P11S])
dbd-2::mNG
dbd-2::mNG(ju2187[P11S])
dbd-2::mNG(ju2315[P11S])
B
body length (normalized)
1.5
1.0
0.5
0.0
ns
****
ns
****
WT
dbd-2(P11S)
gmap-1(0)
dbd-2(P11S) gmap-1(0)
dbd-2(P11S) gmap-1(0); sec-11(ju2314)
gmap-1(0) sec-11(ju2314)
dbd-2(P11S) sec-11(ju2314)
sec-11(ju2314)
C
body length (normalized)
2.5
2.0
1.5
1.0
0.5
0.0
dbd-2(P11S)::mNG
dbd-2(P11S)::mNG; ju2195
dbd-2(P11S)::mNG; ju2247
dbd-2(P11S)::mNG; ju2248
dbd-2(P11S)::mNG; ju2247*1
D
sec-11(ju2345[K2ochre]) homozygotes
Early L1
L1


Figure S5

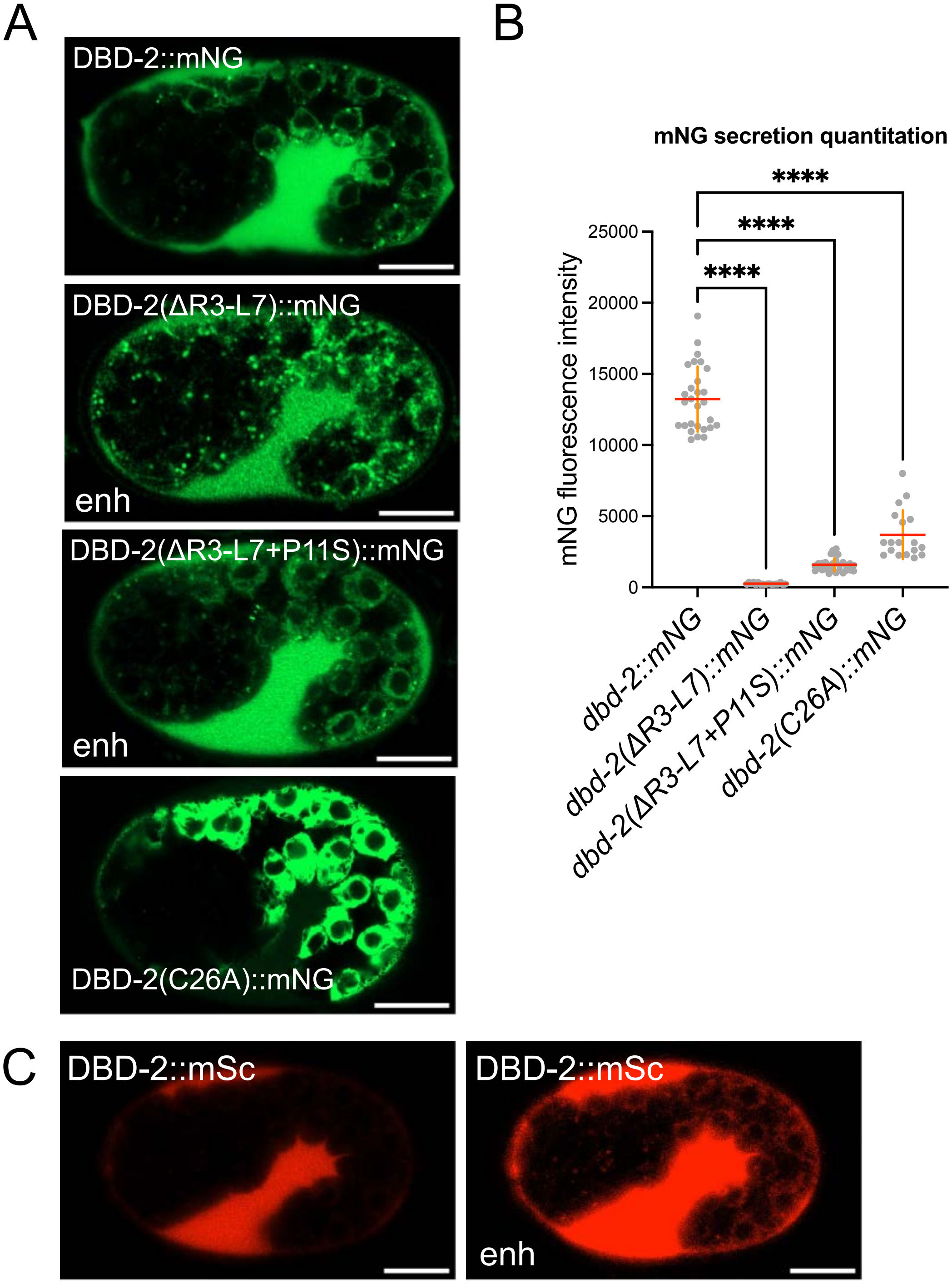

A
DBD-2::mNG
DBD-2(ΔR3-L7)::mNG
enh
DBD-2(ΔR3-L7+P11S)::mNG
enh
DBD-2(C26A)::mNG
B
mNG secretion quantitation
****
****
****
mNG fluorescence intensity
25000
20000
15000
10000
5000
0
dbd-2::mNG
dbd-2(ΔR3-L7)::mNG
dbd-2(ΔR3-L7+P11S)::mNG
dbd-2(C26A)::mNG
C
DBD-2::mSc
DBD-2::mSc
enh


Figure S6
